# A psychosis-linked Nrg1 variant heightens physiological stress and disrupts aversive salience attribution

**DOI:** 10.64898/2026.12.18.775360

**Authors:** Aaron George, Lorna W. Role, David A. Talmage, Prithviraj Rajebhosale

**Affiliations:** Section on Genetics of Neuronal Signaling. National Institute of Neurological Disorders & Stroke, Bethesda MD; Section on Circuits, Synapses & Molecular Signaling. National Institute of Neurological Disorders & Stroke, Bethesda MD

## Abstract

Adaptive defensive behavior requires distinguishing threat from safety and appropriate action selection concordant with the imminence of danger. Disruptions in salience attribution have been implicated in psychosis, highlighting the need to resolve how psychosis-associated genetic variation shapes defensive response selection and physiological stress regulation.

Here, we show that a psychosis-associated missense variant in Neuregulin1 (Nrg1 V_321_L), which disrupts membrane-to-nucleus signaling by Nrg1, alters defensive response selection, promotes defensive behavior in the absence of overt threat, and enhances physiological stress responsiveness in male mice. During auditory threat conditioning, mutant mice exhibited an altered defensive response profile characterized by prioritization of escape behaviors over freezing in response to the conditioned tone. This was accompanied by reduced neuronal activation in the lateral amygdala (LA) and anteromedial basolateral amygdala (BLAam).

In an innate threat paradigm of exposure to predator odor, WT mice selectively exhibited increased locomotor activity, movement velocity, and defensive burying in response to a puma urine-soaked pad and not to saline pads; mutant mice displayed defensive behaviors to both puma urine- and saline-soaked pads. This was accompanied by elevated Fos immunoreactivity in the paraventricular nucleus of the hypothalamus (PVH) in mutants relative to WT controls under both conditions. Consistent with this, mutant mice exhibited elevated basal serum corticosterone concentrations, reaching levels comparable to those observed in WT mice following acute mild stress. Despite their higher baseline concentrations, mutants showed a further corticosterone increase following acute mild stress, with a proportional increase comparable to that in WT mice.

Together, these findings identify altered defensive response selection, defensive responding to innocuous stimuli, and elevated basal hypothalamic-pituitary-adrenal (HPA) axis output, accompanied by region-specific changes in amygdala activation in Nrg1 V_321_L mice. Based on these findings we suggest that psychosis-associated loss of nuclear signaling by Nrg1 impairs context-dependent regulation of defensive behavior and stress physiology, providing a potential mechanistic link between genetic vulnerability to psychosis, neurodevelopmental signaling, and maladaptive responses to environmental cues.

## Introduction

Appropriate attribution of salience to behaviorally relevant stimuli is critical for adaptive behavior. Altered salience attribution has been (symptomatically) described across several psychiatric disorders including schizophrenia, anxiety, and substance use disorders ^[1–5]^. Stress can bias salience attribution and contribute to maladaptive behavioral responses; however, the neurobiological mechanisms through which stress alters cue prioritization and action selection, as well as how their dysregulation may contribute to psychiatric disorders, remain incompletely understood ^[6, 7]^.

Neuregulin1 (Nrg1) and its receptor ErbB4 have been implicated in genetic susceptibility to psychiatric disorders and have been shown to modulate top-down attentional control, stress sensitivity, and anxiety-like behaviors in animal models ^[8–10]^. Nrg1 and ErbB4 are synaptic membrane proteins participating in bidirectional signaling ^[11]^. Both proteins engage local lipid kinase signaling at the synaptic membrane as well as membrane-to-nucleus signaling mechanisms in an isoform-specific manner ^[11]^. A missense mutation in Nrg1 resulting in a valine to leucine substitution within the transmembrane domain (V_321_L) was over-transmitted to offspring with psychosis and schizophrenia in a Costa-Rican population ^[12]^. This mutation (Nrg1 V_321_L) alters the gamma secretase cleavage site thereby selectively impairing the membrane-to-nucleus signaling by Nrg1 (nuclear back signaling) ^[13–15]^. Mice carrying the Nrg1 V_321_L mutation show deficits in prepulse inhibition and hippocampal neuronal development, together with dysregulation of a schizophrenia-susceptibility gene network within the hippocampus ^[15]^. Together, these findings identify Nrg1 nuclear back signaling as a disease-relevant component of Nrg1 function and establish the V_321_L mouse as a model for examining the behavioral consequences of its disruption.

In this study, we combined behavioral, neuroendocrine, and neuronal activation analyses to examine defensive response selection and stress regulation in male V_321_L mice. Mutant mice showed altered defensive response strategies during auditory threat conditioning and displayed defensive behaviors toward innocuous stimuli in a predator-odor paradigm. These behavioral alterations were accompanied by region-specific alterations in amygdala and hypothalamic activation. Mutants also exhibited elevated serum corticosterone compared to WT mice at baseline and upon exposure to mild stress. Together, these findings implicate Nrg1 nuclear back signaling in the context-dependent regulation of defensive behavior and basal HPA-axis output, providing a potential link between psychosis-associated genetic variation and maladaptive responses to environmental cues.

## Materials & Methods

### Resource availability

Further information and requests for resources and reagents should be directed to and will be fulfilled by Lead Contact, Dr. Prithviraj Rajebhosale.

Custom code for analysis is available at https://github.com/RajNINDS/George-A.-et-al

### Experimental model and subject details

Experiments used young adult (10-14 weeks) male C57BL/6J (The Jackson Laboratory, stock no. 000664) and Nrg1tm1.1Dtal (C57BL/6-Nrg1tm1.1Dtal/J; stock no. 040044) mice, hereafter referred to as WT and V_321_L mice. The V_321_L colony was maintained as homozygous by crossing homozygous V_321_L mice with each other. The line was maintained by periodic back-crossing to the WT line. Only male mice were used for this study. Unless otherwise noted, mice were group-housed (2-5 per cage) with ad libitum access to food and water on a 12-h light/dark cycle (lights on 06:00-18:00) in a temperature- and humidity-controlled environment. All testing occurred during the light phase. All animal care and experimental procedures were approved by the Animal Care and Use Committee (ACUC) of the National Institute of Neurological Disorders & Stroke (NINDS) under protocols #1490 and #1531.

### Behavioral Testing

#### Auditory threat conditioning

Auditory threat conditioning was performed in two near-infrared (NIR) Video Fear Conditioning Systems (Med Associates, Fairfax, VT, USA), each consisting of a chamber (W 24.1 x D 30.5 x H 21 cm) housed in a sound-attenuating cubicle. Stimulus delivery and video capture (30 frames/s) were controlled by VideoFreeze software (version 3.03.00.00; Med Associates).

##### Handling

mice were individually handled by the experimenter for 5 min daily in the testing room using the cupped-hand method for three consecutive days before the training session^[16]^.

##### Training

The chamber used for the training session contained a steel grid floor and white acrylic walls and was illuminated by NIR light. Before each mouse, the chamber was cleaned with 70% ethanol. The training session lasted 10 min. Mice were given 2 min at the start of the session for chamber habituation, which was followed by three tone-shock pairings. Each tone (30 s, 80 dB SPL, 5 kHz) co-terminated with a foot shock (2 s, 0.8 mA). Pairings were separated by 2 min, and mice remained in the chamber for 2.5 min after the final pairing.

##### Recall

The recall session began 24 h after the end of the training session. To minimize contextual generalization, the recall session was conducted in a modified chamber with black-striped plastic walls and a smooth white acrylic floor covering the steel grid. The chamber was illuminated only by NIR light and was cleaned with Peroxigard RTU (Virox Technologies) before each mouse was introduced into the chamber. The recall session lasted 5 min. Mice were given 2 min at the start of the session for chamber habituation, followed by the delivery of the same tone used during training (30 s, 80 dB SPL, 5 kHz). No shock was administered at the end of this tone. Mice remained in the chamber for 2.5 min after the tone. After the session, mice were returned to their home cage and kept in a dedicated light cycle-controlled holding room until the next procedure.

During both training and recall sessions, the chambers were cleaned thoroughly with water and re-scented with the appropriate scents (ethanol/peroxigard) between mice.

#### Predator odor exposure

24h prior to exposure, mice were individually housed to facilitate experimental handling and minimize odor transfer between cagemates. Mice were transported to the holding room at least 12h prior to behavioral testing to minimize transport stress and allow for habituation. Animals were assigned to either saline (SAL) or predator odor (PO) groups using block randomization stratified by original homecage, ensuring that cage mates were balanced across both groups whenever possible.

##### Exposure

Predator odor exposure was conducted in a dedicated behavior room in a vented mouse cage (L 38.1 x W 18.4 x H 13 cm) with 1300 cm^3^ of autoclaved Sani-Chip Hardwood mouse bedding, identical to home cage bedding, spread onto the cage floor. The cage roof was removed and replaced with a thin Plexiglas sheet to contain predator odor within the cage, as well as to allow for overhead recording of activity using a web camera (30 frames/s). For the predator odor, 500 µL of puma urine (Mt. Lion Pee; Maine Outdoor Solutions LLC) was applied to a 10.2 x 10.2 cm, 16-ply gauze pad (VWR, Cat# 82004-764) secured to a polystyrene Petri dish (Corning) which in turn was superglued to the cage walls in the corner of the cage. The cage was not connected to airflow via the vent during odor exposure. Separate cage setups were used for each condition to prevent cross-contamination of odors (saline or predator odor). Control mice were exposed to 500 µL of 0.9% saline applied to the gauze pad. Immediately after odor application, mice were placed in the center of the cage and allowed to freely explore the arena for 5 minutes. During placement and removal from the exposure arena, mice were handled by the tail. All saline exposures were conducted before the predator odor was brought into the behavior room. Cage bedding and gauze pads were changed after each session of both saline and predator odor exposure. Cages were thoroughly rinsed with tap water and dried to minimize scent contamination between sessions. Following odor exposure, mice were returned to their home cages.

#### Open field test

##### Handling

mice were individually handled by the experimenter for 5 min daily in the testing room using the cupped-hand method for three consecutive days before the open-field testing.

##### Open field test

Open field testing took place in a L 40.6 cm x W 40.6 cm x H 30.5 cm chamber with smooth blue plastic walls and flooring. Overhead lights illuminated the chamber floor to 820 lux. The chamber was cleaned with 70% ethanol 3 min before each mouse was placed in the center, allowing the ethanol cleaner to evaporate. Each open field session was recorded from a top-down view (30 frames/s). After 5 min, mice were removed from the arena and returned to their home cage and the dedicated holding room. Placement and removal from the arena were carried out via tail handling. Fecal pellets on the chamber floor were counted at the end of the session to assess stress-induced defecation.

#### Behavioral Analysis

#### Auditory threat conditioning

##### Freezing

Freezing behavior was quantified using EthoVision XT (version 16.0.1536; Noldus). Freezing was defined as periods in which no motion could be detected other than breathing. The averaging interval (10-15 samples at 30 samples/s) and the activity threshold to be classified as “frozen” were adjusted per video by an experimenter blind to genotype until automated scoring matched visual assessment of freezing. This adjustment was to prevent misclassification of freezing behavior based on contrast differences between training and recall contexts. Each freezing instance was defined as being no shorter than 0.10 s. In both the training and recall sessions, freezing was summed within 30s bins and quantified as the percent time spent freezing.

##### Freezing response classification

Within the recall session, three 30s intervals were defined: the Pre-Tone period (the 30 s before the onset of the tone), the Tone Response period (when the tone was played), and the Post-Tone period (the 30s interval immediately following the end of the tone presentation). Mice that demonstrated at least a 10-percentage-point increase in percent time spent freezing from the Pre-Tone period to the Tone Response period were defined as High Responders. Mice that demonstrated less than a 10-percentage-point increase in freezing were classified as Low Responders^[16]^.

##### Locomotor responses

The velocity (cm/s) of mice within each session was obtained from EthoVision XT and calculated based on the center-point of each mouse with an averaging interval of 1 sample (30 samples/s). Velocity was averaged within 4s bins across the training session and 30s bins across the recall session. No track smoothing was applied. Escape jumps were defined as instances in which all four paws of the mouse left the chamber floor during the Tone Response period in the recall session. Escape jumping behavior was scored as present or absent by an experimenter blind to genotype, depending on whether mice made at least one jump.

#### Predator odor exposure

##### Freezing

Predator odor responses were analyzed using EthoVision XT by an experimenter blind to genotype. Blinding to odor exposure was not possible due to discoloration of the gauze pad by predator urine. Freezing was scored in EthoVision and defined as activity (pixel change across the arena) falling below 0.01%, corresponding to immobility other than movement associated with breathing. Contrast and detection settings were set for each video of odor exposure to minimize classification of bedding movement as mouse activity. Activity was averaged across 5 samples (30 samples/s) to prevent small movements of bedding from being associated with mouse activity during freezing bouts. Bouts of freezing shorter than 0.10 s were excluded. The amount of time spent freezing was summed across the entire 5-min session and reported as percent time spent freezing.

##### Mobility

Mouse mobility was defined as the percentage of the detected body area that changed between consecutive samples, averaged across 10 samples (30 samples/s). The percent mobility was reported across the 5-min session in 30-s bins as well as averaged across either the first half or second half of the 5-min session. Mobility was automatically categorized into periods of low mobility (classified as “immobile”) where mobility was less than or equal to 4%. This immobile classification was used to identify periods where the center-point of the mouse remained in one area of the cage and the area defined as its body was either motionless (other than breathing movements) or changing slightly due to sniffing or grooming behaviors. Freezing is a quantification of pixel change throughout the entire arena, whereas immobility is based on the mouse’s detected body area changing between samples. Bouts of immobility shorter than 0.10 s were excluded. Immobility was summed across the entire 5-min session and reported as time (s) spent immobile.

##### Velocity

The velocity (cm/s) was calculated based on the center-point of each mouse with an averaging interval of 1 sample (30 samples/s) with no track smoothing. Velocity was averaged over 30 s bins across the 5 min odor exposure session and across the second half of the session.

##### Occupancy analysis

Spatial occupancy was analyzed using a custom script implemented in R. Tracking data, consisting of trial timestamps and two-dimensional center coordinates (cm), and arena region-of-interest (ROI) coordinates generated by EthoVisionXT were imported using the readxl package.

Tracking positions were considered valid when both X and Y coordinates were available. Brief gaps in tracking data were corrected by linear interpolation of both spatial coordinates using the actual trial timestamps. Interpolation was restricted to gaps for which the elapsed time between the preceding and subsequent valid positions was ≤110 ms. Longer gaps and missing positions at the beginning or end of recordings were excluded without extrapolation. Both observed and interpolated positions were included in subsequent analyses.

To account for differences in arena geometry across recordings, each arena was defined by its four corner coordinates and centered at the origin. A reference arena was generated separately for each experimental group using the median position of each corresponding corner. Individual arenas and tracking coordinates were then transformed to match the corresponding reference arena, preserving each tracked point’s relative position within the arena using a triangle-based mapping procedure (piecewise affine transformation).

Spatial occupancy was quantified by assigning normalized tracking coordinates to a two-dimensional grid of 0.5 x 0.5 cm bins (0.25 cm^2^ per bin). For each animal, occupancy within each spatial bin was expressed as the percentage of total tracking frames. Individual occupancy maps were averaged within each experimental group, with equal weighting of animals regardless of the number of usable tracking frames. Group-averaged occupancy maps were subsequently smoothed using a two-dimensional Gaussian kernel with a standard deviation (σ) of 1.6 cm.

Occupancy heatmaps were visualized using linear color scales that were consistent across all four experimental groups. Occupancy was expressed as the mean percentage of usable tracking frames per spatial bin. Heatmaps were interpolated for smoother visualization without changing the underlying spatial bins or occupancy estimates.

##### Odor pad visits

Visits and revisits to the odor pad during each session were tracked by EthoVisionXT. The region defined as the odor pad was drawn along the boundaries of the gauze pad. Visits to the odor pad region were tracked based on the center-point of the mouse. To exit the odor pad region, the center-point had to cross a threshold 4 cm beyond the region border. This exit threshold prevented lingering investigations of the odor pad from being counted as multiple entries and exits. Subsequent entries into the region were defined as revisits, and the number of revisits was analyzed.

##### Pad burying

Coverage of the gauze pad by cage bedding was quantified through manual tracing in Fiji (calibrated from cage dimensions, 18 pixels/cm) by an experimenter blind to genotype. From the first video frame of the exposure session, the total pad area was traced. From the last video frame of the session in which the mouse was not on the gauze pad, the area of the gauze pad covered by cage bedding (not including the Petri dish) was traced, then divided by the traced total gauze pad area and expressed as percent odor pad buried.

##### Digging

Digging behaviors were manually quantified from odor exposure video (30 frames/s) by an experimenter blind to genotype. Blinding to condition was not possible due to predator odor discoloration of the gauze pad. A digging bout was defined as a period of 1s or longer in which the mouse moved bedding away from itself or towards the gauze pad with its paws or snout.

#### Tissue Processing & Immunofluorescence

Sixty minutes after the end of the recall session (threat conditioning) or odor exposure session (predator odor exposure), mice were deeply anesthetized with isoflurane and transcardially perfused with 1xPBS followed by 4% paraformaldehyde (PFA) in PBS. Brains were post-fixed overnight in 4% PFA and cryoprotected in 30% sucrose for 24h. After cryoprotection, brains were embedded in OCT Compound (Tissue Tek), flash frozen, and stored at -80 °C. Coronal sections (50 µm) were cut on a cryostat at -21°C and collected serially into six wells containing 1xPBS, such that each well contained every sixth section (300 µm apart). From one well per mouse, free-floating sections containing the basolateral amygdala (BLA) of fear-conditioned mice and the paraventricular nucleus of the hypothalamus (PVH) of odor-exposed mice were selected. These sections were first washed in 1xPBS (three washes 10 min each), then blocked for 2 h at room temperature (20 to 22 °C) in blocking solution (1xPBS containing 2% Triton X-100 (PBST) and 10% normal donkey serum (NDS)). Sections were then incubated in a primary antibody solution (0.1% PBST and 1%NDS) containing a guinea pig anti-c-Fos monoclonal antibody (Synaptic Systems, Cat# 226 308, clone Gp108B5, RRID: AB_2905595, Lot 1-35, concentration: 1:500) overnight at 4 °C with constant gentle agitation. The next day, sections were washed in PBST (three washes 10 min each). This was followed by incubation with secondary antibody solution (0.1% PBST and 1%NDS) containing Alexa Fluor 647-conjugated donkey anti-guinea pig IgG (H+L) (Jackson ImmunoResearch, Cat# 706-605-148, RRID: AB_2340476; Lot 176475; concentration: 1:1000) for 2 h at room temperature with constant gentle agitation. Following secondary incubation, sections were washed in PBST (three washes 10 min each), then in 1x PBS (two washes 10 min each). Brain sections were then mounted using Fluoromount-G™ Mounting Medium with DAPI (Invitrogen, Cat# 00-4959-52).

#### Fluorescent In situ hybridization

In situ hybridization was performed using the RNAScope multiplex v2 assay (ACD) using manufacturer recommended protocols available at - https://acdbio.com/ on 25µm cryosections representing bregma levels: - 0.94, -1.22, -1.34, and -1.46 mm using a C1 probe against *slc17a7* (vGlut1; Cat No. 416631).

### Imaging and analysis

#### Quantification of Fos+ cells in the BLA

Imaging for Fos quantification was performed on an Olympus VS200 wide-field slide-scanner microscope at 20x magnification, with 21 z-steps sampled 1.18 µm apart. Exposure and imaging settings were constant across animals.

Acquired whole slice images were cropped around the amygdala to reduce file size, and the images were z-projected using a maximum intensity projection in FIJI^[17]^. The boundaries of the BLA at each bregma location were assessed by the shape of the external and amygdalar capsules according to the Paxinos and Franklin mouse brain atlas. The distance from bregma for each hemisphere was assigned independently considering the order of the sections within the series and the neighboring anatomical landmarks. Five BLA images were selected per mouse across a range spanning -1.06 to -1.56 mm from bregma.

The boundaries of the external and amygdalar capsules were traced as a single ROI in FIJI, hereafter referred to as the B/LA capsule. The area of each B/LA capsule ROI was measured within FIJI. The analyze particles function in Fiji was used to identify Fos+ cells within the B/LA capsule. Coordinate data for each Fos+ cell were saved along with the coordinates for the corresponding ROIs.

##### Shape normalization and spatial mapping of amygdala Fos+ cells

Spatial analyses were performed using a custom R script. Capsule outlines and Fos+ cell coordinates were imported from paired CSV files at five bregma levels: -1.06, -1.22, -1.34, -1.46, and -1.56 mm. Capsule outlines and cell positions were expressed in the same image coordinate system and centered using the capsule polygon centroid.

At each bregma level, capsule outlines were scaled to unit area and represented by radial profiles sampled at 360 equally spaced angles. A common template was generated from the pointwise median of the radial profiles across WT and V_321_L samples for each bregma location and rescaled to an area of 1. Fos+ cells were mapped onto this template while preserving their angular position and fractional distance from the capsule centroid to its boundary.

##### Mapping of amygdala subregions

Reference regions of interest defining the capsule, LA, BLAam, and BLAal were traced from images from Hintiryan et al. using the polygon tool in FIJI and stored as CSV files^[18]^. The ROIs were aligned to the corresponding bregma-specific template. Subregion assignments were generated on a 360 x 360 grid using signed distances to the reference subregion boundaries. These distance fields were smoothed with a Gaussian filter (σ=12.5 grid pixels), and each location within the capsule was assigned to the subregion with the largest smoothed signed-distance value. This produced a continuous partition without gaps or overlaps. Individual Fos+ cells were assigned to subregions using their normalized coordinates. Fos+ cell densities were calculated as total number of Fos+ cells within each subregion across bregma locations divided by the total area of each subregion across bregma locations.

##### Kernel density estimation

Spatial distributions of Fos+ cells were estimated separately for each animal and bregma level using an isotropic Gaussian kernel with a fixed bandwidth of σ=0.11 normalized units. Estimates were evaluated on a common 300 x 300 grid at each bregma level. Each cell-centered kernel was restricted to the capsule boundary and renormalized to integrate to 1 within the capsule, correcting for kernel mass extending beyond the boundary. The summed kernel estimate for each animal was subsequently normalized to integrate to 1. Animal-level maps were averaged within genotype, giving each animal equal weight regardless of its Fos+ cell count. Genotype difference maps were calculated by subtracting the WT mean map from the V_321_L mean map at each grid location. Genotype maps were displayed using a common color scale across bregma levels and groups.

#### Quantification of *Slc17a7/*vGlut1+ cells in the BLA

Imaging of RNAScope FISH was done using a Nikon Ti2 spinning disk confocal microscope. All slides in an experiment were imaged using identical settings. Images were acquired by capturing the whole B/LA and using z-steps of 1µm using a 40x silicon oil immersion objective. Image analysis was performed in FIJI. Images were z-projected using maximum intensity projection and the amygdalar capsule was manually outlined. Slc17a7+ cells were manually counted using the cell counter plugin in FIJI.

#### Corticosterone and ACTH measurements

##### Group allocation and blood collection

Animals were assigned to either baseline (BL) or acute mild stress (AMS) groups using block randomization stratified by original homecage, ensuring that cage mates were balanced across both groups whenever possible. All mice were single housed 2 days before blood collection to minimize time from accessing the cage to blood collection. Trunk blood was collected between ZT5 and ZT6 (11:00-12:00) for both experimental groups, to be closer to the circadian nadir, when circulating corticosterone is lowest^[19]^. Mice were anesthetized with isoflurane and rapidly decapitated within 3 min of initial cage disturbance (removal of the home cage from the colony room).

Mice designated to undergo acute mild stress paradigm were handled in cupped hands for 5 min for 3 consecutive days before open field testing described earlier. These mice were handled to minimize stress from transfer to the arena, so that corticosterone levels reflect stress-induced differences from the open field. 30min after removal from the OFT, mice were decapitated and trunk blood was collected between ZT5 and ZT6 as described above.

##### Serum collection and corticosterone ELISA

Trunk blood (0.5-1 mL) was obtained from each animal and collected into a microcentrifuge tube without anticoagulant. Tubes were incubated at room temperature for 1h to allow for blood to coagulate. Blood samples were then centrifuged at 3000xg for 10 min at 4°C. Serum, identified as the clear straw-colored layer, was isolated and centrifuged again to remove residual red blood cells that might have been aspirated into the serum during transfer. Serum samples were aliquoted and stored at -80 °C. Corticosterone analysis was performed using a mouse corticosterone ELISA kit (Abcam, Cat# ab323743) according to the manufacturer’s instructions. Standards and samples from both baseline and acute stress conditions (diluted 1:2) were loaded onto the same plate in duplicate. Absorbance was measured at 450nm and 560nm (reference channel). Optical density (OD) measurements were corrected by subtracting the absorbance at 560nm from that at 450nm. Corrected OD values were averaged across technical replicates, and corticosterone concentrations were estimated by inverse interpolation using a four-parameter logistic (4PL) standard curve separately for each assay run. Concentrations were multiplied by the dilution factor and expressed as ng/mL.

##### ACTH ELISA

ACTH ELISA was performed on frozen serum aliquots from the same samples mentioned above using the mouse/rat ACTH ELISA kit (Abcam, Cat# ab263880) according to the manufacturer’s instructions. Standards and samples from both baseline and acute stress conditions (diluted 1:2) were loaded onto the same plate in duplicate. Absorbance was measured at 450nm. ACTH concentrations were determined by interpolating blank-corrected ODs from the 4PL standard curve. Concentrations were multiplied by the dilution factor and expressed as pg/mL.

### Statistical Analysis

Statistical analyses were performed using GraphPad Prism and custom R scripts. Comparisons between two independent groups were performed using two-tailed unpaired t-tests, with Welch’s correction where indicated. Paired t-tests were used to compare matched data such as pretone-tone pairs within animals. Data involving genotype and stimulus or stress condition were analyzed using ordinary two-way ANOVA. Repeated measurements were analyzed using two-way repeated-measures ANOVA with Geisser–Greenhouse correction where indicated. The factors, test statistics, degrees of freedom, and p values for individual analyses are reported in the Results and figure legends.

Following ANOVA, pairwise comparisons were performed as specified for each analysis. Bonferroni multiple-comparisons tests or uncorrected Fisher’s least significant difference (LSD) tests were used.

Differences in the proportions were assessed using binomial tests, with the corresponding WT proportion used as the reference probability.

Genotype differences in the spatial distribution of Fos+ cells were assessed separately at each bregma level using animal-level permutation tests. Each animal’s boundary-corrected kernel density estimate was normalized to integrate to 1 before averaging within genotype, giving animals equal weight independently of their Fos+ cell counts. The test statistic was the integrated squared difference between the genotype-average maps. Genotype labels were reassigned while maintaining the original group sizes, using 3,432 label assignments. Animals, rather than individual cells or grid locations, were the independent experimental units. P-values were adjusted across the five bregma levels using the Benjamini-Hochberg procedure^[20]^.

Corticosterone fold changes were calculated from geometric means and presented descriptively. Confidence intervals for these ratios were estimated using the leave-one-out procedure described in the figure legends. Sample sizes are specified in the figure legends. Statistical significance was defined as p≤0.05, or q≤0.05 following Benjamini-Hochberg correction. Exact p values were reported where available, and findings were interpreted in the context of effect magnitudes, uncertainty, and consistency across measurements rather than solely according to the significance threshold^[21]^. Outliers were detected using Grubbs’ method^[22]^. Effect sizes, confidence intervals, and all test statistics and multiple comparisons are reported in the statistical reporting table.

Experimental schematics were created using BioRender.

### Key resources table

| **Reagent / Resource** | **Source** | **Identifier** |
|---|---|---|
| **Antibodies** |  |  |
| anti-c-Fos (Guinea pig monoclonal) | Synaptic Systems | Lot 1-35; Cat#226 308; RRID: AB_2905595 |
| anti-Guinea pig IgG (H+L)-AlexaFluor 647 (Donkey polyclonal) | ImmunoResearch | Lot 176475; Cat#706-605-148; RRID: AB_2340476 |
| **Chemicals, peptides, and recombinant proteins** |  |  |
| Fluoromount-G™ Mounting Medium, with DAPI | Invitrogen | Cat#00-4959-52 |
| Clear Nail Polish | Electron Microscopy Sciences | Cat#72180 |
| PredatorPee® 100% Mountain Lion Urine | Maine Outdoor Solutions LLC | Cat#92016 |
| 0.9% Sodium Chloride Injection, USP | Hospira | Cat#00409-4888-06 |
| PBS pH 7.4 (10x) | Gibco | Cat#70011044 |
| PBS pH 7.4 (1x) | Gibco | Cat#3358187 |
| Heparin sodium salt from porcine intestinal mucosa | Sigma-Aldrich | Cat#H3393-10KU |
| Paraformaldehyde, 32% w/v aq. soln, mathanol-free | Thermo Scientific | Cat#04377.9M |
| Isofluorane (Forane, USP) | Baxter Healthcare Corporation | Cat#1001936060 |
| Triton™ X-100 | Sigma-Aldrich | Cat#X100-500ML |
| Glycerol | Sigma-Aldrich | Cat#G5516-1L |
| Normal Donkey Serum | Jackson Immuno Research | Cat#017-000-121 |
| PERoxigard® RTU | Virox Technologies Inc. | Cat#29101-CONT |
| Tissue-Plus™ O.C.T. Compound | Fisher Healthcare | Cat#23730571 |
| Critical commercial assays |  |  |
| Corticosterone ELISA Kit | Abcam | Cat#ab323743 |
| Mouse/ Rat ACTH ELISA Kit | Abcam | Cat#ab263880 |
| RNAscope Multiplex Fluorescent Reagent Kit v2 | Advanced Cell Diagnostics | Cat#323100 |
| **Experimental models: Organisms/strains** |  |  |
| Mouse: C57BL/6J; wild-type | The Jackson Laboratory | Jax Strain # 000664 |
| Mouse: C57BL/6-Nrg1tm1.1Dtal: Nrg1tm1.1Dtal/J | The Jackson Laboratory | Jax Strain # 040044 |
| **Software and algorithms** |  |  |
| VideoFreeze™ Software (v3.03.00.00) | MED Associates, INC. | Cat#SOF-843; RRID SCR_014574<br>https://med-associates.com/product/videofreeze-video-fear-conditioning-software/ |
| Ethovision XT (v 16.0.1536) | Noldus Information Technology | RRID: SCR_000441<br>https://noldus.com/ethovision |
| Fiji (ImageJ, v 1.54p) | ImageJ | RRID: SCR_002285<br>https://imagej.net/software/fiji/downloads |
| GraphPad Prism (v 11.1.0) | GraphPad Software | RRID: SCR_002798<br>https://www.graphpad.com/updates/prism-11-1-0-release-notes |
| Custom code for image analysis & spatial occupancy analysis | This study | https://github.com/RajNINDS/George-A.-et-al |
| **Other** |  |  |
| Superfrost Plus™ Microscope Slides, White Tab | Fisherbrand | Cat#1255015 |
| Corning® Rectangular No. 1 1/2 Cover Glass | Corning | Cat#2980-246 |
| NIR Video Fear Conditioning System | MED Associates, Inc. | Cat# MED-VFC-USB-M; RRID: SCR_016928 |
| 16-ply Gauze Pad | VWR | Cat#82004-764 |
| Falcon® 100 x 15mm Polystyrene Petri Dish | Corning | Cat#351029 |

## Results

### Disrupted Nrg1 nuclear back signaling alters behavioral responses to cue-conditioned threat

To determine whether disruption of Nrg1 nuclear back signaling alters defensive responses to learned threat-predictive cues, we first compared male WT and V_321_L mice in an auditory threat-conditioning paradigm. In this paradigm, an initially innocuous auditory stimulus acquires threat significance through pairing with mild electrical foot shocks, allowing us to assess how this learned association guides the selection of defensive behaviors (**Figures 1 & S1**).

**Figure 1:**
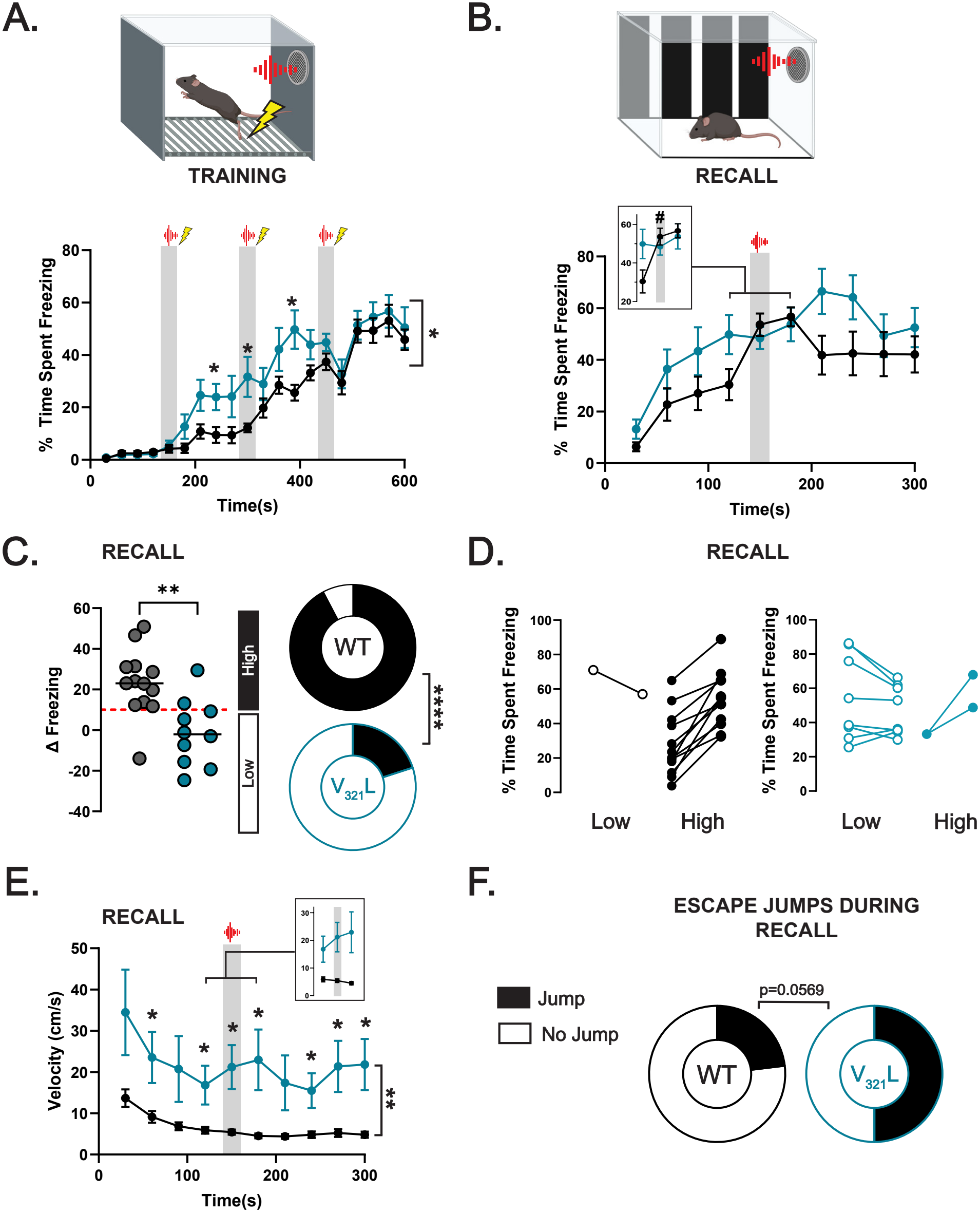
Loss of Nrg1 nuclear back signaling alters cue-conditioned threat response behaviors. **A.** (**Top**) Schematic of the cue-conditioned threat training paradigm. (**Bottom**) Time course showing percentage of time spent freezing during the training session. Grey bars with red symbols represent the 30s tone (conditioned stimulus) which co-terminated with a mild footshock represented by the yellow lightning bolt symbols. There were statistically significant differences between the genotypes over time. Two-way RM ANOVA: Genotype x Time p=0.047 (*), F (7.137, 149.9) = 2.088. See statistical reporting table for details on all Bonferroni-corrected multiple comparisons. **B.** (**Top**) Schematic of the cued threat recall paradigm. (**Bottom**) Time course showing percentage of time spent freezing during the recall session. Each datapoint represents freezing behavior in a 30s bin and error bars represent SEMs. WT (black, N=13 mice), V_321_L (teal, N=10 mice). A statistically significant Genotype x Time interaction was found in the tone response (**inset**). Inset shows three time bins corresponding to the pre-tone, tone (grey bar), and post-tone response. Two-way RM ANOVA: Genotype x Time p=0.0041(**) F (2, 42) = 6.297; Bonferroni corrected multiple comparisons- WT: pre-tone vs. tone p=0.0001(#), pre-tone vs. post-tone p<0.0001(#); Pre-tone: WT vs. V_321_L p=0.0147 (*). **C.** (**Left**) Freezing response to the conditioned tone during recall was quantified as the difference in freezing between the 30s tone period minus the time bin directly preceding the tone onset (ΔFreezing). There was a significant difference between the genotypes. Two-tailed unpaired t-test with Welch’s correction p=0.0020 (**), t=3.573, df=19.48. A ΔFreezing value of 10 or more was classified as a “High Responder”. Values less than 10 were classified as a “Low Responder”. The red dashed line delineates this threshold. Each data point represents an individual animal. (**Right**) Donut plots showing population-level differences in High (black fill) vs. Low (white fill) responding mice between the genotypes. There was a significant difference in the population composition in V_321_L mice, Binomial test p<0.0001. **D.** Dumbbell plots showing the change in percentage time spent freezing from pre-tone to tone period for individual mice separated by responder status- low responders (left, open circles) and high responders (right, filled circles). (**Left**) WT: High responders (two-tailed paired t-test p<0.0001(****), t=7.312, df=11). (**Right**) V_321_L: Low responders (two-tailed paired t-test p=0.138, t=1.673, df=7). **E.** Time course showing velocity of movement during the recall session. Each datapoint represents velocity in a 30s bin. WT (black, N=13 mice), V_321_L (teal, N=10 mice). There was a significant difference in the velocity measurements between the genotypes. Two-way RM ANOVA: Genotype p=0.0062 (**) F (1, 21) = 9.247, Time p=0.0141 F (1.824, 38.29) = 4.974; Bonferroni-corrected multiple comparisons: All indicated WT vs. V_321_L p<0.05 (*). The grey bar with red symbol represents the 30s tone presentation. Inset shows the velocity during the pre-tone, tone, and immediate post-tone time bins showing divergent responses between WT and V_321_L mice. **F.** Donut plots showing population-level differences in mice that jump (black fill) vs. do not jump (white fill) in response to the recall tone between the genotypes. V_321_L group showed a deviation from the population distribution of jumpers vs. non-jumpers of the WT group, Binomial test p=0.0569.

On the training day, WT and V_321_L mice were exposed to three tone-shock pairings. The following day, mice were placed in a novel chamber and exposed to the conditioned tone alone without any shocks. Freezing behavior and movement velocity were quantified during training. During recall, we quantified freezing, movement velocity, and jumping in response to the conditioned tone to assess both passive and active defensive responses.

During training, freezing increased over time in both WT and V_321_L mice (**Figure 1A**. Two-way RM ANOVA Time p<0.0001 F (7.137,149.9) = 56.06). V_321_L mice showed greater freezing overall than WT controls (Two-way RM ANOVA Genotype p=0.0431 F (1,21) = 4.633). We found a significant interaction effect between Genotype and Time indicating an altered temporal profile of freezing behavior between the genotypes (Two-way RM ANOVA Genotype x Time p=0.047 F (7.137,149.9) = 2.088). To further characterize this temporal pattern, we quantified freezing within five defined training phases: baseline (the period before the first tone presentation), each of the three tone presentations, and the post-tone period (extending from the end of the third tone to the end of the session) (**Figure S1A**). V_321_L mice exhibited greater freezing than WT controls during the second tone presentation (Two-way RM ANOVA Genotype x Time p=0.0078 F (2.754,57.84) = 4.532. Bonferroni corrected post hoc comparison Tone2: WT vs. V_321_L p=0.0326). Freezing increased further between the second and third tone presentations in WT mice (p<0.0001), whereas no significant additional increase was detected in V_321_L mice (p=0.4299).

We next analyzed movement velocity to determine whether the altered freezing profile during training was accompanied by changes in locomotor responses that could reflect active defensive behavior such as escape attempts. Following placement into the chamber, movement velocity declined rapidly in WT mice but remained elevated in V_321_L mice, despite initially similar velocities (**Figure S1B, inset**). Throughout the training session, V_321_L mice exhibited greater movement velocity than WT controls (**Figure S1B**; Two-way RM ANOVA Genotype p=0.0032, F(1, 21)= 11.04). Velocity varied over time in both genotypes, with a different temporal profile between genotypes (Two-way RM ANOVA Time p<0.0001, F(3.126, 65.65)= 15.31; GenotypexTime p=0.0003, F(3.126, 65.65)= 7.112). To determine whether elevated velocity during shock delivery reflected enhanced shock-associated responses rather than higher ongoing velocity, we subtracted each mouse’s velocity in the immediately preceding time bin from its velocity in the shock presentation bin. V_321_L mice exhibited greater shock-associated increases in velocity than WT controls (**Figure S1B**; Two-way RM ANOVA Genotype p=0.0012, F(1, 21)= 13.94. Bonferroni post hoc comparisons, WT vs. V_321_L: Shock1 p=0.0071; Shock2 p=0.0077; Shock3 p=0.0399). Tone-associated changes in velocity (ΔVelocity) did not differ significantly between genotypes (**Figure S1b’**;Two-way RM ANOVA Genotype p=0.2645, F(1, 21)= 1.314). V_321_L mice also exhibited greater movement velocity during each of the three shock-presentations (Bonferroni corrected post hoc comparisons, WT vs. V_321_L: Shock1 p=0.0093; Shock2 p=0.0057; Shock3 p=0.0317).

Together, these findings indicate altered defensive responding in V_321_L mice during threat-conditioning training, characterized by an altered temporal profile of freezing, elevated overall movement velocity, and exaggerated shock-evoked locomotor responses.

We next examined defensive responding during recall, when mice were exposed to the conditioned tone in a novel chamber without foot shocks. Freezing varied over time (**Figure 1B**; Two-way RM ANOVA Time p<0.0001, F(2.350, 49.36)= 14.87), with no significant overall Genotype effect or GenotypexTime interaction (Two-way RM ANOVA Genotype p = 0.1136, F(1, 21) = 2.725; GenotypexTime p=0.1642, F(2.350, 49.36)= 1.836). However, examination of the periods immediately before, during, and after tone presentation revealed different temporal patterns between the genotypes (**Figure 1B, inset**; Two-way RM ANOVA GenotypexTime p=0.0041, F(2, 42)= 6.297). WT mice increased freezing in response to the conditioned tone, whereas V_321_L mice showed no significant tone-associated increase (Bonferroni corrected post hoc comparisons, pre-tone vs. tone: WT p=0.0001; V_321_L p>0.9999).

To directly compare the magnitude of the tone response between genotypes, we calculated the difference in freezing between the 30s tone presentation and the time bin immediately preceding tone onset (ΔFreezing). V_321_L mice exhibited a smaller tone-associated increase in freezing than WT controls (**Figure 1C**; Welch’s two-tailed unpaired t-test p=0.0020, t=3.573). Mice were classified as high responders (ΔFreezing ≥ 10 percentage points) or low responders (ΔFreezing < 10 percentage points), using a previously established threshold ^[16]^. The V_321_L group showed a shift toward low responding relative to the WT population distribution (**Figure 1C-D**; binomial test p<0.0001). Thus, WT mice increased freezing in response to the conditioned cue, whereas this cue-associated increase in freezing was diminished in V_321_L mice.

We next analyzed movement velocity to determine whether this altered freezing response was accompanied by potential changes in escape-like behavior. V_321_L mice exhibited greater movement velocity overall during recall (**Figure 1E**; Two-way RM ANOVA Genotype p=0.0062, F(1, 21)= 9.247). Velocity varied over time, but its temporal profile did not differ significantly between genotypes (Two-way RM ANOVA Time p=0.0141, F(1.824, 38.29)= 4.974; GenotypexTime p=0.4385, F(1.824, 38.29)= 0.8187). Elevated velocity in V_321_L mice was also evident across the periods immediately before, during, and after tone presentation (**Figure 1E, inset**). A greater proportion of V_321_L mice exhibited escape jumps in response to the recall tone, although this difference fell short of the statistical significance threshold of 0.05 (**Figure 1F**; binomial test p=0.0569).

To assess whether elevated movement during threat conditioning and recall was also evident outside these threat paradigms, we examined locomotor behavior in an open-field test. Neither movement velocity nor distance traveled differed significantly between genotypes (**Figure S1C**; Two-way RM ANOVA Genotype, velocity: p=0.6807, F(1, 7)= 0.1842; distance: p=0.8975, F(1, 7)= 0.01784). Together, these findings indicate altered defensive responding during recall in V_321_L mice, characterized by diminished cue-associated freezing and greater escape-like response to the conditioned cue.

### Disrupted Nrg1 nuclear back signaling reduces recall-associated Fos expression in specific amygdala subregions

The lateral (LA) and basolateral amygdala (BLA) integrate learned threat information and contribute to the selection of defensive responses ^[23, 24]^. We therefore examined whether altered defensive responding in V_321_L mice was accompanied by differences in recruitment of these regions by quantifying Fos immunoreactivity 1 h after recall. We specifically quantified differences in the lateral amygdala (LA) and the anteromedial and anterolateral subdivisions of the basolateral amygdala (BLAam and BLAal, respectively) given the differential connectivity of these amygdala subregions with other brain regions ^[18]^ (**Figures 2 & S2**). Fos+ cells were mapped across five rostro-caudal levels spanning bregma -1.06 to -1.56 mm in WT and V_321_L mice (**Figure 2A**). V_321_L mice exhibited lower Fos+ cell density overall than WT controls following threat recall (**Figure 2B**; Two-way RM ANOVA Genotype p=0.0137, F(1, 12)= 8.321). Fos+ cell density differed across subregions, with the magnitude of the genotype difference varying by region (Two-way RM ANOVA Region p<0.0001, F(1.178, 14.14)= 43.62; GenotypexRegion p=0.0118, F(1.178, 14.14)= 7.757). V_321_L mice showed reduced Fos+ cell density in the LA and BLAam as compared to WT mice, whereas no significant differences were detected between genotypes in the BLAal (Bonferroni corrected post hoc comparisons, WT vs. V_321_L: LA p=0.0192; BLAam p=0.0071; BLAal p=0.3515).

**Figure 2:**
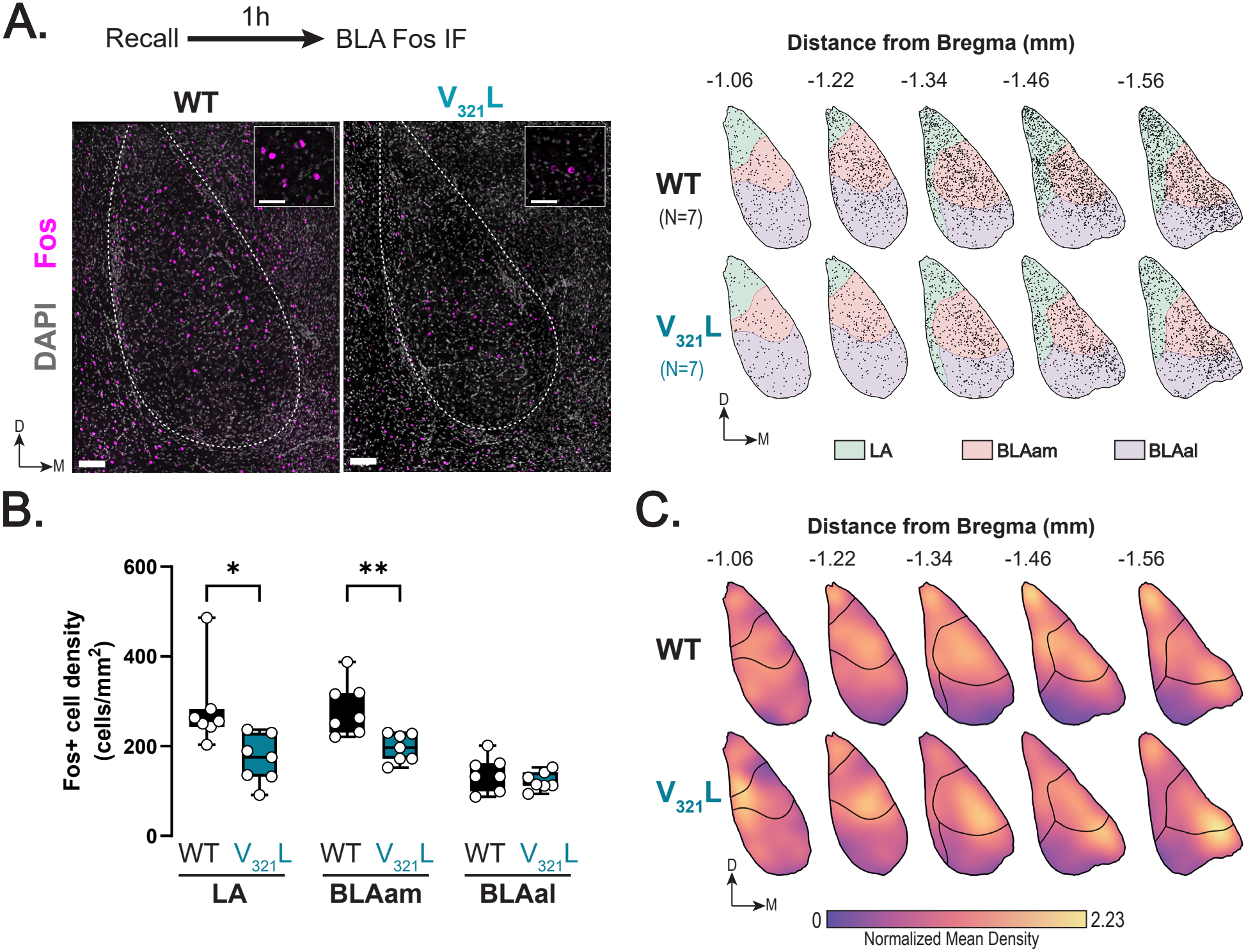
Loss of Nrg1 nuclear back signaling reduces number of activated cells and alters the spatial pattern of threat recall induced B/LA activation. **A.** (**Left**) Mice were sacrificed 1h following the recall session for Fos immunofluorescence (IF). Representative images of BLA Fos immunoreactivity (magenta) in WT and V_321_L mice at bregma -1.22. The dotted line outlines the B/LA structure encapsulated within the external and amygdalar capsules. Scale bar=100µm. Insets show Fos staining in a digitally magnified region from within the BLA. Scale bar=50µm. (**Right**) Shape normalized reconstructions of all profiled B/LA sections from WT and V_321_L mice arranged by bregma location from anterior (left) to posterior (right). B/LA subdivisions are shaded in different colors - Lateral amygdala (LA, green); Anteromedial subdivision of the basolateral amygdala (BLAam, red); and Anterolateral subdivision of the basolateral amygdala (BLAal, purple). Each dot represents a single Fos+ cell mapped to its location relative to the outline of the B/LA structure it was counted from. (N=7 mice/genotype). **B.** Quantification of Fos+ cell density in B/LA subregions. V_321_L mice show a significant reduction in Fos+ cell density in the LA and BLAam relative to WT mice. Two-way RM ANOVA Genotype x Region p=0.0118(*) F (1.178, 14.14) = 7.757; Region p<0.0001(****) F (1.178, 14.14) = 43.62; Genotype p=0.0137(*) F (1, 12) = 8.321. Bonferroni-corrected multiple comparisons: LA: WT vs. V_321_L p=0.0192(*); BLAam: WT vs. V_321_L p=0.0071(**); BLAal: WT vs. V_321_L p=0.3515. Box plots show the interquartile intervals and whiskers represent the range of the dataset. **C.** Genotype-average normalized KDE maps showing the spatial distribution of Fos+ cells at each bregma level. Each animal’s KDE was normalized to integrate to 1 before averaging within genotype, giving animals equal weight independently of total Fos+ cell counts. Colors indicate relative probability density, with a common scale across maps. Internal lines delineate LA, BLAam, and BLAal. Spatial distributions differed between genotypes at bregma -1.46 and - 1.56 mm (animal-level permutation tests; Benjamini–Hochberg-adjusted q=0.044 at both levels).

V_321_L mice exhibited a smaller total B/LA area than WT controls (**Figure S2A**; Welch’s two-tailed unpaired t-test p=0.041). Excitatory neurons comprise the majority of BLA neurons and of the neurons recruited by conditioned threat ^[25–27]^. We therefore examined whether the smaller B/LA area was accompanied by a reduction in excitatory neuron number. We performed RNAscope fluorescent in situ hybridization using probes against Slc17a7 transcripts, which encode vesicular glutamate transporter 1 (vGlut1). No significant difference between WT and V_321_L mice was detected in the number of *slc17a7*/vGlut1+ cells in the sampled sections (**Figure S2A**; two-tailed paired t-test p=0.6367). To determine whether the reductions in Fos+ cell density were accompanied by fewer Fos+ cells, we also compared absolute cell counts across subregions in WT and V_321_L mice. V_321_L mice exhibited fewer Fos+ cells overall, with the genotype difference varying across subregions (**Figure S2B**; Two-way RM ANOVA Genotype p=0.0043, F(1, 12)= 12.33; GenotypexRegion p=0.0169, F(1.287, 15.45)= 6.432). Fos+ cell counts were significantly reduced in BLAam and fell short of the statistical significance threshold in LA (Bonferroni corrected post hoc comparisons, WT vs. V_321_L: LA p=0.0564; BLAam p=0.0042; BLAal p=0.1895). Together, these findings indicate region-specific reductions in amygdala Fos expression following threat recall in V_321_L mice, without a detectable reduction in excitatory neuron number in the sampled sections of WT and V_321_L mice. Beyond differences in the number and density of Fos+ cells, we next examined their spatial distribution within the B/LA. Functionally distinct neuronal populations exhibit spatial organization within the BLA, including topographical biases in valence encoding and projection-defined populations ^[18, 28, 29]^. We mapped Fos+ cell positions onto shape-normalized B/LA outlines at each bregma level and applied a Gaussian kernel to each cell to generate spatial density maps. Maps were averaged across animals within each genotype to visualize the distribution of recall-associated Fos expression across rostro-caudal levels (**Figure S2C**). Each animal’s map was normalized before averaging within genotype, allowing us to compare relative spatial distributions independently of differences in total Fos+ cell counts while giving each animal equal weight (see methods for details). The spatial distribution of Fos+ cells differed between WT and V_321_L mice at the two most posterior levels examined (**Figure 2C**. Animal-level permutation tests with Benjamini-Hochberg correction across bregma levels: -1.46 mm q=0.044; -1.56 mm, q=0.044). At the more posterior levels, (V_321_L-WT) difference maps showed a dorsal reduction and ventral enrichment in relative Fos+ cell spatial distribution. Together, these findings indicate that reduced recall-associated Fos expression in V_321_L mice is accompanied by altered spatial recruitment at specific rostro-caudal locations within the B/LA.

### V_321_L mice exhibit defensive responses toward an innocuous stimulus

To determine whether altered defensive behaviors in V_321_L mice extended beyond learned threat cues, we examined behavior during exposure to pads soaked with either saline (SAL) or puma urine as a predator odor (PO) (**Figures 3 & S3**). Spatial occupancy maps suggested different patterns of engagement with the pads across genotypes and stimulus conditions. WT mice predominantly occupied the central and distal portions (away from the pad) of the arena during saline exposure, whereas predator-odor exposure produced distinct hotspots near the pad and at the opposite end of the arena. V_321_L mice instead showed prominent occupancy near the saline pad. The overall occupancy pattern of V_321_L mice during predator-odor exposure resembled that of WT mice, although the pad-associated hotspot was less prominent (**Figure 3B**).

**Figure 3.**
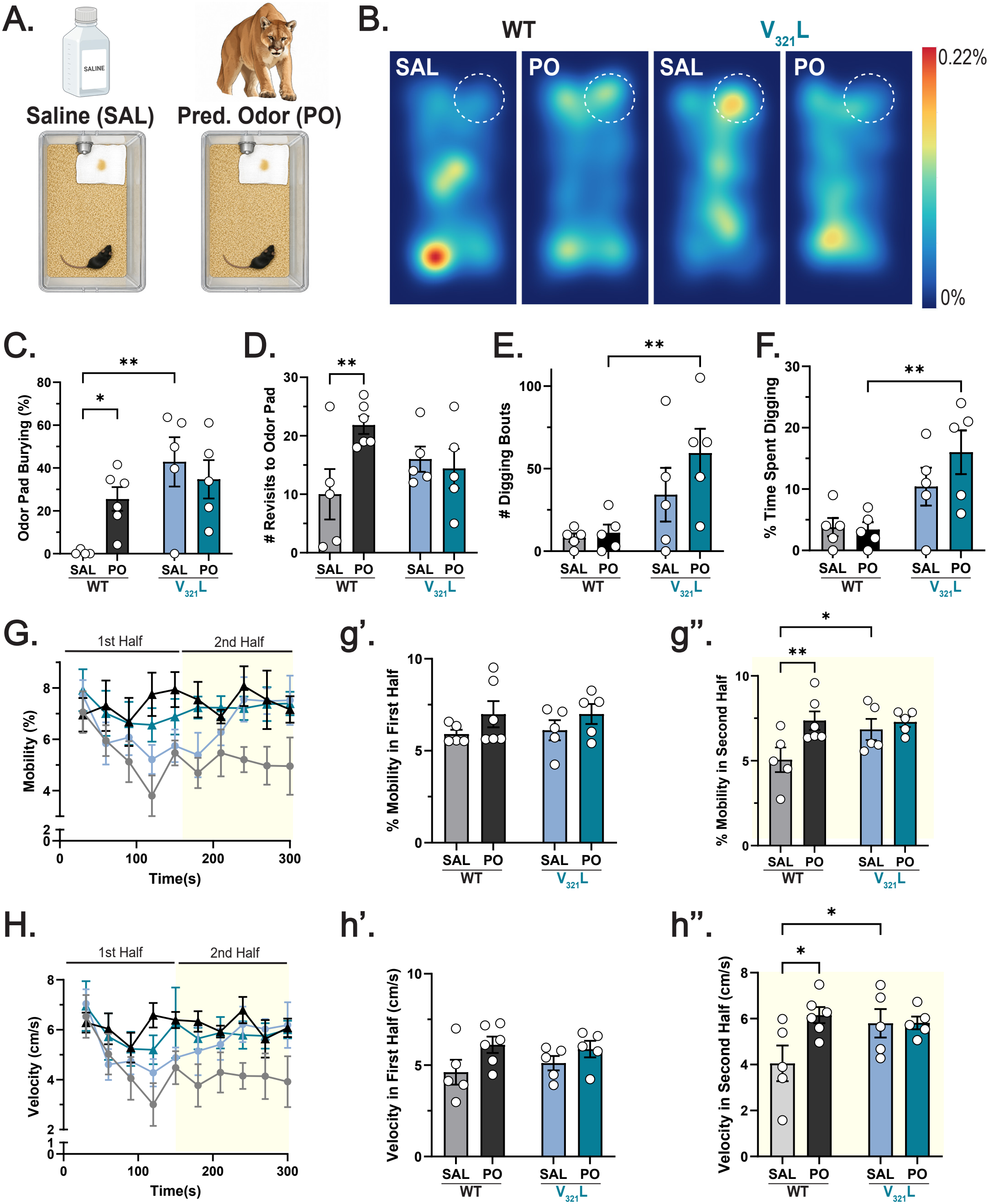
V_321_L mice display defensive responses to innocuous stimuli. <u>For all plots</u>: WT-SAL (grey), WT-PO (black), V_321_L-SAL (periwinkle), V_321_L-PO (teal). <u>For the time resolved plots</u>: SAL-circles, PO-triangles. <u>For bar graphs</u>: each data point represents one animal. (N=4-6 mice per genotype per condition) and error bars represent SEMs. **A.** Schematic of the behavioral paradigm. Mice were exposed to either saline (SAL) or puma urine (predator odor-PO) in a cage containing bedding. Behavioral responses were scored over a 5min exposure. **B.** Heatmaps showing the average percentage of the movement track at every location within the arena. Circles in the top right corners represent the approximate position of the odor pad as shown in panel A. The color of the heatmap is given by the legend located alongside. **C.** Odor pad burying: Quantification of percent area of the odor pad covered with bedding at the end of the exposure sessions. WT mice selectively bury the PO pad whereas V_321_L mice bury the pad regardless of the presence of threat. Two-way ANOVA, Genotype x Condition p=0.0589 F (1, 16) = 4.138, Genotype p=0.006 (**) F (1, 16) = 10.01, Fisher’s LSD: WT-SAL vs. WT-PO p=0.0475 (*), V_321_L - SAL vs. V_321_L -PO p=0.4847, WT-SAL vs. V_321_L -SAL p=0.003 (**). **D.** Predator odor exposure increased revisits to the odor pad in WT mice. V_321_L mice showed no significant differences between saline and predator odor exposure (Pad revisits: Two-way ANOVA, Genotype x Condition p=0.0352 (*) F (1, 17) = 5.237, Fisher’s LSD: WT-SAL vs. WT-PO p=0.0097 (**), V_321_L -SAL vs. V_321_L -PO p=0.7106). **E, F.** Digging: V_321_L mice showed increased digging behavior compared to WT mice (**E**) Number of digging bouts was higher in V_321_L mice: Two-way ANOVA, Genotype p=0.0047 (**) F (1, 16) = 10.74. Fisher’s LSD: WT-SAL vs. V_321_L -SAL p=0.1239, WT-PO vs. V_321_L -PO p=0.0083 (**)). (**F**) V_321_L mice showed increased percentage of time spent digging during exposure to predator odor: Two-way ANOVA, Genotype p=0.0017 (**) F (1, 16) = 14.20. Fisher’s LSD: WT-PO vs. V_321_L -PO p=0.003 (**), WT-SAL vs. V_321_L -SAL p=0.0856). **G, H.** Predator odor exposure increased mobility (**G, g’, g’’**) and velocity of movement (**H, h’, h’’**) in WT mice. V_321_L mice showed no significant differences between saline and predator odor exposure. (**G**) Time resolved plot of mobility between genotypes and conditions. Each data point represents a 30s time bin with the standard error of the mean (SEM) represented by the error bars. Bars above the plot indicate the periods quantified in panels **g’** and **g’’** (Two-way RM ANOVA Time p=0.0438 F (2.191, 35.05) = 3.321, Group p=0.0676 F (3, 16) = 2.894).(**g’**) % mobility in the first half of the exposure trial (**g’’**) % mobility in the second half of the exposure trials (Two-way ANOVA, Condition p=0.0276 F (1, 17) = 5.804. Fisher’s LSD: WT-SAL vs. WT-PO p=0.0095 (**), WT -SAL vs. V_321_L -SAL p=0.0448). (**H**) Time resolved plot of velocity between genotypes and conditions. Each data point represents a 30s time bin with the standard error of the mean (SEM) represented by the error bars. Bars above the plot indicate the periods quantified in panels **h’** and **h’’** (Two-way RM ANOVA Time p=0.0124 F (2.841, 48.29) = 4.119, Group p=0.0657 F (3, 17) = 2.892). (**h’**) velocity in the first half of the exposure trial (**h’’**) velocity in the second half of the exposure trials (Two-way ANOVA, Genotype x Condition p=0.0661 F (1, 17) = 3.856. Fisher’s LSD: WT-SAL vs. WT-PO p=0.0108 (*), WT-SAL vs. V_321_L -SAL p=0.0359 (*)).

To characterize pad-directed defensive behaviors, we first quantified burying, a response in which rodents cover aversive stimuli, including sources of predator odor with bedding ^[30]^. WT mice showed selective burying of the predator odor pad over the saline pad in line with the aversive nature of the predator odor, whereas V_321_L mice buried pads under both conditions without a clear condition-dependent difference (**Figure 3C**; Two-way ANOVA Genotype p=0.0060, F(1, 16)=10.01. Uncorrected Fisher’s LSD, SAL vs. PO: WT p=0.0475; V_321_L p=0.4847). Importantly, V_321_L mice exhibited greater burying of the saline pad than WT controls, while no significant genotype difference was detected for the predator-odor pad (uncorrected Fisher’s LSD, V_321_L vs. WT: SAL p=0.0030; PO p=0.4114). The effect of odor condition on pad burying appeared to differ between genotypes (Two-way ANOVA Genotype x Condition p=0.0589, F(1, 16)=4.138).

We next quantified pad revisits to determine whether stimulus condition altered repeated engagement with the pad representing threat assessment-like behavior. The condition-dependent pattern of revisits differed between WT and V_321_L mice (**Figure 3D**; Two-way ANOVA GenotypexCondition p=0.0352, F(1, 17)=5.237). WT mice revisited the predator-odor pad more frequently than the saline pad, whereas no clear condition-dependent difference was detected in V_321_L mice (uncorrected Fisher’s LSD, SAL vs. PO: WT p=0.0097; V_321_L p=0.7106). We next quantified defensive digging, an active defensive behavior elicited by predator odor ^[16]^. V_321_L mice exhibited more defensive digging bouts and spent more time digging overall than WT controls (**Figure 3E-F**; Two-way ANOVA Genotype, digging bouts: p=0.0047, F(1, 16)=10.74; time spent digging: p=0.0017, F(1, 16)=14.20).

Having observed defensive burying directed toward the saline pad in V_321_L mice, we next examined how locomotor behavior evolved during the exposure sessions. Mobility and velocity followed broadly similar initial trajectories across groups, but their patterns diverged later in the session: WT mice exposed to saline showed gradually decreasing activity in line with habituation, which was not seen in the presence of predator odor. V_321_L mice exposed to saline initially showed a decrease in activity similar to WT mice; however, halfway through the exposure session, they displayed increased activity resembling that observed during predator-odor exposure (**Figures 3G-H**. Two-way RM ANOVA Time, mobility: p=0.0438, F(2.191, 35.05)=3.321; velocity: p=0.0124, F(2.841, 48.29)=4.119). These time-course patterns prompted follow-up analyses of the second half of the session.

During the second half, WT mice exhibited greater mobility under predator odor than saline, whereas no clear condition-dependent difference was detected in V_321_L mice (**Figure 3g’’**; uncorrected Fisher’s LSD, SAL vs. PO: WT p=0.0095; V_321_L p=0.5991). Evidence for a GenotypexCondition interaction was weaker for this measure (Two-way ANOVA GenotypexCondition p=0.1204, F(1, 17)=2.674). Similarly, WT mice exhibited greater movement velocity under predator odor than saline, whereas V_321_L mice showed little difference between conditions (**Figure 3h’’**; uncorrected Fisher’s LSD, SAL vs. PO: WT p=0.0108; V_321_L p=0.9819). V_321_L mice exhibited greater velocity than WT controls during saline exposure (uncorrected Fisher’s LSD, V_321_L vs. WT: SAL p=0.0359; PO p=0.6513), with suggestive evidence of a GenotypexCondition interaction (Two-way ANOVA GenotypexCondition p=0.0661, F(1, 17)=3.856). Thus, during the later portion of the session, saline-exposed V_321_L mice displayed a locomotor profile resembling that observed during predator-odor exposure rather than the lower activity of saline-exposed WT controls.

To determine whether the active responses to predator odor were accompanied by changes in passive defensive behavior and overall immobility, we also quantified freezing and total time spent immobile. WT mice showed decreased freezing and spent less time immobile in response to predator odor compared with saline, whereas neither measure changed significantly with predator-odor exposure in V_321_L mice (**Figure S3A-B**; Bonferroni corrected post hoc comparisons, SAL vs. PO: freezing, WT p=0.0147, V_321_L p=0.7678; immobility, WT p=0.0077, V_321_L p=0.3895).

Together, these findings suggest altered salience attribution in V_321_L mice compared to WT mice, with inappropriate assignment of threat significance to an innocuous stimulus in V_321_L mice.

### V_321_L mice exhibit elevated corticosterone concentrations and altered physiological stress regulation

Stress and glucocorticoid signaling can promote inappropriate defensive responses to nonthreatening cues by disrupting threat discrimination^[31]^. Given that V_321_L mice exhibited defensive responding toward an innocuous saline pad, we next examined differences in Fos immunoreactivity in the paraventricular nucleus of the hypothalamus (PVH) following saline or predator-odor exposure as well as serum ACTH and corticosterone at baseline and in response to a mild stressor in WT and V_321_L mice (**Figures 4 & S4**). Representative sections showed higher PVH Fos expression in V_321_L mice than WT controls under both conditions, including exposure to the innocuous saline pad (**Figure 4A**). This qualitative observation suggests that inappropriate defensive responding to saline in V_321_L mice may be accompanied by increased recruitment of hypothalamic stress-related circuitry.

**Figure 4.**
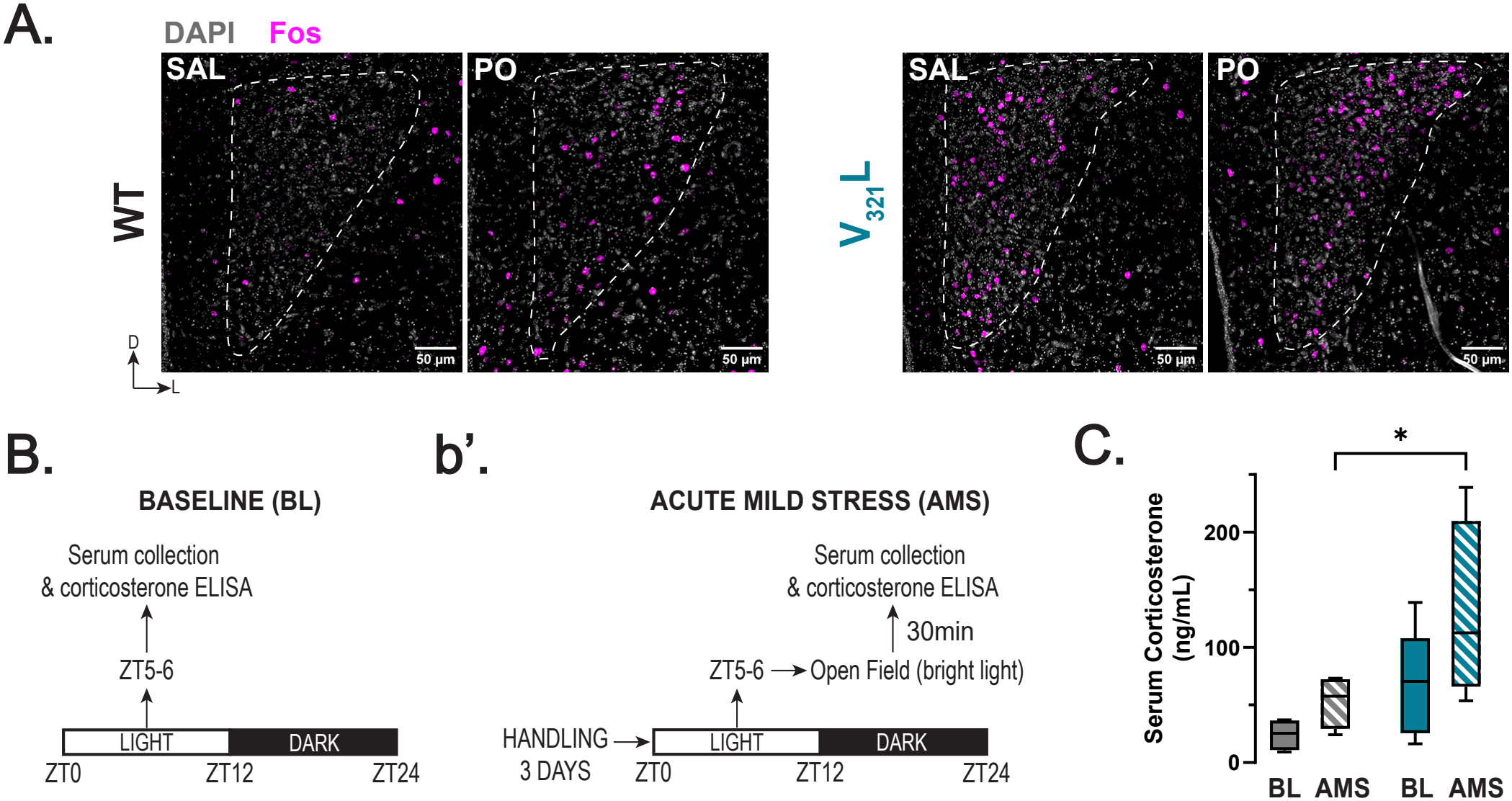
V_321_L mice show elevated basal and stress-associated HPA axis activity. **A.** Representative images of Fos immunoreactivity (magenta) in the paraventricular nucleus of the hypothalamus (PVH-outlined in white) from WT (left) and V_321_L (right) mice exposed to either saline (SAL) or puma urine (PO) showing elevated numbers of Fos+ cells in the V_321_L mice. Scale bar=50µm. **B.** Schematic of experimental timeline. Baseline corticosterone was profiled from WT and V_321_L mice between ZT5 and 6. Trunk blood was rapidly collected within 3min of opening the cage. Corticosterone was measured from serum. (**b’**). Acute mild stress: mice were handled for 3 days. On the fourth day, mice were placed in an open field arena with bright overhead lighting for 5min. 30 min later mice were sacrificed and trunk blood was collected for corticosterone measurement from serum. **C.** Serum corticosterone measurements from WT (dark grey) and V_321_L (teal) mice at baseline (BL) (solid fill) and after the acute mild stress (AMS) paradigm (striped) are displayed as box and whisker plots. Lines within the boxes represent the median and whiskers represent the range of the dataset. V_321_L mice show elevated serum corticosterone responses. Two-way ANOVA Genotype p=0.0232 (*) F (1, 13) = 6.616. Fisher’s LSD WT-AMS vs. V_321_L-AMS p=0.0415 (*). WT-BL (N=4 mice), WT-AMS (N=4 mice), V_321_L-BL (N=5 mice), and V_321_L-AMS (N=4 mice).

We hypothesized that challenges eliciting only a mild stress response in WT mice would produce heightened physiological responses in mutants. We measured serum ACTH and corticosterone at baseline and following an acute mild stress (AMS) paradigm. Samples were collected between ZT5 and ZT6 to capture low basal corticosterone concentrations in WT mice (**Figure 4B**). For AMS, mice were handled for three consecutive days to reduce handling-related stress before exposure to a brightly illuminated open field for 5 min, with serum collected 30 min later (**Figure 4b’**). This design allowed us to examine genotype differences under low basal conditions and following a challenge intended to elicit a modest physiological response in WT mice. Preliminary ACTH measurements showed numerically higher concentrations in V_321_L mice, particularly following AMS (**Figure S4A**). WT mice showed a modest increase in serum corticosterone following AMS, consistent with the intended mild challenge, although the baseline-to-AMS comparison was not significant (**Figure 4C**; uncorrected Fisher’s LSD, BL vs. AMS p=0.4076). V_321_L mice exhibited higher corticosterone concentrations overall than WT controls (Two-way ANOVA Genotype p=0.0232, F(1, 13)=6.616), with a significant genotype difference following AMS (uncorrected Fisher’s LSD, WT vs. V_321_L p=0.0415).

To characterize the relative magnitude of these differences, we compared geometric mean corticosterone concentrations across conditions and genotypes. Relative to WT controls, V_321_L corticosterone concentrations were approximately 2.5-fold higher at baseline and 2.3-fold higher following AMS (**Figure S4B**). WT mice showed an approximately 2-fold increase following AMS, with a similar proportional increase in V_321_L mice despite their higher baseline concentrations (**Figure S4C**). These estimates suggest elevated corticosterone output in V_321_L mice under both conditions, consistent with increased HPA-axis activity.

We also quantified defecation during the AMS paradigm, as psychological stress can increase fecal output through hypothalamic corticotropin releasing factor (CRF)-dependent mechanisms^[32]^. A greater proportion of V_321_L mice than WT controls produced fecal pellets during the 5-min open-field exposure (**Figure S4D**). Together, these findings suggest that V_321_L mice exhibit elevated physiological stress output even under conditions selected to minimize stress in WT mice.

## Discussion

Our findings suggest that Nrg1 nuclear back signaling contributes to aligning defensive responses to the behavioral significance of environmental stimuli and regulating physiological stress output. WT mice increased freezing in response to a learned threat cue and preferentially directed defensive burying toward predator odor. In contrast, V_321_L mice exhibited exaggerated locomotor responses to foot shock, diminished cue-associated increases in freezing during recall, and defensive burying of an innocuous saline pad. These differences were accompanied by selective changes in amygdala recruitment, smaller B/LA area, and elevated corticosterone concentrations. Thus, disrupted Nrg1 nuclear signaling appears to alter which stimuli engage defensive responses and how those responses are expressed.

WT mice generally increased freezing during the conditioned tone, whereas most V_321_L mice did not (**Figures 1 & S1**). WT and V_321_L mice both increased freezing during training, but mutants exhibited substantially greater shock-associated increases in movement velocity. Thus, diminished tone-associated freezing during recall does not reflect a failure to detect or respond to the aversive outcome. Mutants also exhibited elevated velocity during recall, and a greater proportion displayed cue-evoked escape jumps. Together, these findings suggest altered defensive action selection, in which strong reactivity to aversive events is associated with diminished freezing response to the cue predicting them.

The elevated recall velocity appears dependent on the testing situation rather than a generalized hyperactivity phenotype, as we did not detect a genotype difference in the open field test (**Figures 1 & S1**). Although the recall chamber differed in visual, tactile, and olfactory features, testing occurred in the same room with the same chamber dimensions. V_321_L mice also exhibit altered neurogenesis and granule-cell maturation in the dentate gyrus, providing a potential substrate for altered contextual discrimination^[15]^. Adult-born dentate granule cells contribute to distinguishing similar contexts^[33]^. Generalization across shared features of the training and recall environments could consequently increase the expectation of danger and bias the selection of active defensive responses.

Defensive responding toward the saline pad extends this interpretation beyond residual cues associated with threat conditioning. WT mice increased burying in response to predator odor, whereas V_321_L mice also directed burying toward the innocuous saline pad (**Figure 3**). Mutants retained WT-like responses to predator odor, suggesting that abnormal function involves an expansion of the conditions under which defensive behaviors are recruited, rather than a loss of responsiveness to threat. The locomotor time courses further suggest that this inappropriate engagement develops over the course of the exposure session. WT mice showed lower activity later in the saline session, whereas saline-exposed V_321_L mice initially reduced their activity but subsequently developed a locomotor profile resembling that observed during predator-odor exposure. This pattern may reflect delayed assignment of aversive significance or a failure to sustain behavioral downregulation as evidence accumulates that the setting is innocuous. In either case, the combination of pad-directed burying and increased activity later in the session suggests that the mutants’ behavior is poorly matched to the absence of overt threat. The convergence of these behavioral findings with elevated corticosterone suggests that altered stimulus evaluation and physiological stress regulation may be related components of the V_321_L phenotype. WT mice showed a modest corticosterone increase following the mild stress challenge, whereas mutants exhibited higher concentrations overall and following AMS (**Figure 4**). Similar proportional increases across genotypes suggest an elevated level of glucocorticoid output rather than a selectively amplified fold response to the challenge. Such an elevated physiological state could increase the likelihood that ambiguous or innocuous input engages defensive behavior, while inappropriate defensive engagement could itself sustain arousal. The behavioral and endocrine phenotypes may therefore reinforce one another rather than represent independent consequences of the mutation.

Stress can alter the specificity of defensive responding, not simply its magnitude. Corticosterone-dependent regulation of GABAergic transmission in the LA can increase threat generalization^[31]^. In V_321_L mice, elevated glucocorticoid output could interact with altered circuit development or inhibitory regulation to weaken the selectivity of defensive recruitment.

The amygdala provides a plausible substrate for altered aversive responses. BLA ensembles encode the negative significance of noxious stimulation independently of sensory detection. Following peripheral nerve injury, normally innocuous input recruits these ensembles and elicits aversive responses^[34]^. These findings demonstrate that altered recruitment of amygdala populations can allow innocuous sensory information to acquire aversive significance.

Our Fos maps identify selective reductions in LA and BLAam recruitment, without a detectable reduction in BLAal (**Figure 2**). These subdivisions participate in distinct cortical and subcortical networks, making regional differences relevant to how sensory, contextual, and regulatory information is integrated^[18]^. Within the BLA, Rspo2+ and Ppp1r1b+ excitatory populations support opposing valence-related behaviors and interact through reciprocal inhibitory mechanisms^[28]^. Thus, in addition to reduction in Fos+ cell numbers, mutant mice might have an imbalance in recruitment of different subpopulations and microcircuits within the BLA. The relative shift toward ventromedial Fos expression at the posterior bregma levels further suggests a change in the spatial organization of recruitment. Together, the regional and spatial findings raise the possibility that disrupted Nrg1 nuclear signaling disrupts the balance of local valence-related populations and the long-range networks in which they participate.

The smaller B/LA area suggests that altered recruitment may occur within a structurally different circuit (**Figure S2**). Excitatory neuron counts in the sampled sections were comparable between genotypes, raising the possibility that reduced area reflects changes in neuropil rather than a corresponding loss of excitatory neurons. Altered dendritic arborization is a plausible contributor as Nrg1 nuclear signaling has been implicated in regulation of dendritic development in other systems. Nuclear targeting of the Nrg1 intracellular domain is required for normal cortical and hippocampal neuron dendritic growth, and V_321_L Nrg1 fails to restore dendritic development in Nrg1-deficient neurons^[14]^. Changes in GABAergic neurons, glia, or their processes could also contribute to the smaller B/LA and affect the organization of its local networks.

Nrg1 signaling is positioned to influence both circuit architecture and inhibitory regulation. ErbB4 signaling maintains GABAergic transmission in the amygdala^[35]^. Nrg1 nuclear signaling may influence the same networks through complementary effects on dendritic organization, gene expression, and connectivity. Altered integration of cortical and hippocampal inputs could consequently change how principal neurons interact with inhibitory networks and which populations are recruited by environmental cues.

Cingulate circuitry offers a candidate link between stimulus evaluation and defensive action selection. Distinct neuronal populations in the anterior cingulate cortex (ACC) encode safety and danger and regulate escape through opposing pathways^[36]^. Disrupted cortical regulation could therefore alter both the threshold for initiating defensive behavior and the selection of freezing versus active responses. In the context of our findings, altered recruitment of cortical-amygdala networks could allow information that normally constrains defensive responding to engage an inappropriate balance of regulatory and aversion-related circuits.

This altered relationship between environmental information and behavioral significance is at the heart of the aberrant salience attribution model in psychosis. Aberrant salience attribution models propose that otherwise irrelevant information acquires inappropriate significance and has been associated with psychotic symptoms and vulnerability to psychosis^[2, 5]^. Our findings address the aversive domain of this process; the psychosis-associated V_321_L mutation in Nrg1 changes the conditions under which stimuli recruit defensive behavior, alongside elevated physiological stress output. We do not propose that V_321_L mice model psychotic symptoms. Rather, their phenotype suggests that psychosis-associated genetic variation can disrupt the alignment of stimulus significance, physiological state, and defensive action selection.

Nrg1 nuclear back signaling may provide a point of convergence between genetic effects on circuit development and stress-dependent regulation of aversive significance. Previous work links this pathway to neuronal maturation and regulation of a schizophrenia-susceptibility gene network^[15]^; the present findings extend its consequences to defensive behavior and stress physiology. Developmental alterations in connectivity could make defensive circuits more susceptible to physiological stress, while elevated stress output could further bias their recruitment. Recent reassessments of the aberrant salience model have questioned whether its exclusive emphasis on dopaminergic mechanisms adequately accounts for the phenomenon^[2, 37]^. The V_321_L mouse offers an opportunity to investigate how disrupted developmental signaling and stress-sensitive circuit regulation contribute to inappropriate assignment of aversive significance.

Our findings support a model in which psychosis-associated disruption of synapse-to-nucleus signaling affects the interaction between circuit organization and physiological stress, increasing vulnerability to inappropriate assignment of aversive significance.

## Author Contributions

L.W.R, D.A.T, and P.R conceived and designed the study; A.G, and P.R performed experiments and collected data; P.R generated custom analysis scripts, performed statistical analyses and data visualization; A.G wrote the first draft of the manuscript; A.G, L.W.R, D.A.T, and P.R edited the manuscript; L.W.R, D.A.T, and P.R supervised the study; L.W.R, D.A.T, and P.R acquired funding and performed administrative management of the project. Corresponding author: P.R.

### Acknowledgements

This research was supported (in part) by the Intramural Research Program (ZIANS009424, ZIANS009416) of the National Institutes of Health (NIH), National Institute of Neurological Disorders and Stroke (NINDS). The contributions of the NIH author(s) were made as part of their official duties as NIH federal employees, are in compliance with agency policy requirements, and are considered Works of the United States Government. However, the findings and conclusions presented in this paper are those of the author(s) and do not necessarily reflect the views of the NIH or the U.S. Department of Health and Human Services.

In addition, we would like to thank Ya-Jun Zhang, Taylor Muir, and the Porter Neuroscience Research Center Animal Facility for mouse colony management and Li Bai, Becca Alvarez, and Edward Gardner for technical assistance with project management.

## Funding

<u>National Institute of Neurological Disorders and Stroke (NINDS)</u>

ZIANS009416: LW Role (PI)

ZIANS009424: DA Talmage (PI), P Rajebhosale, A George

<u>Brain and Behavior Research Foundation (BBRF)</u>

Grant# 33680: P Rajebhosale (PI), A George

---

**Supplementary Figure 1.**
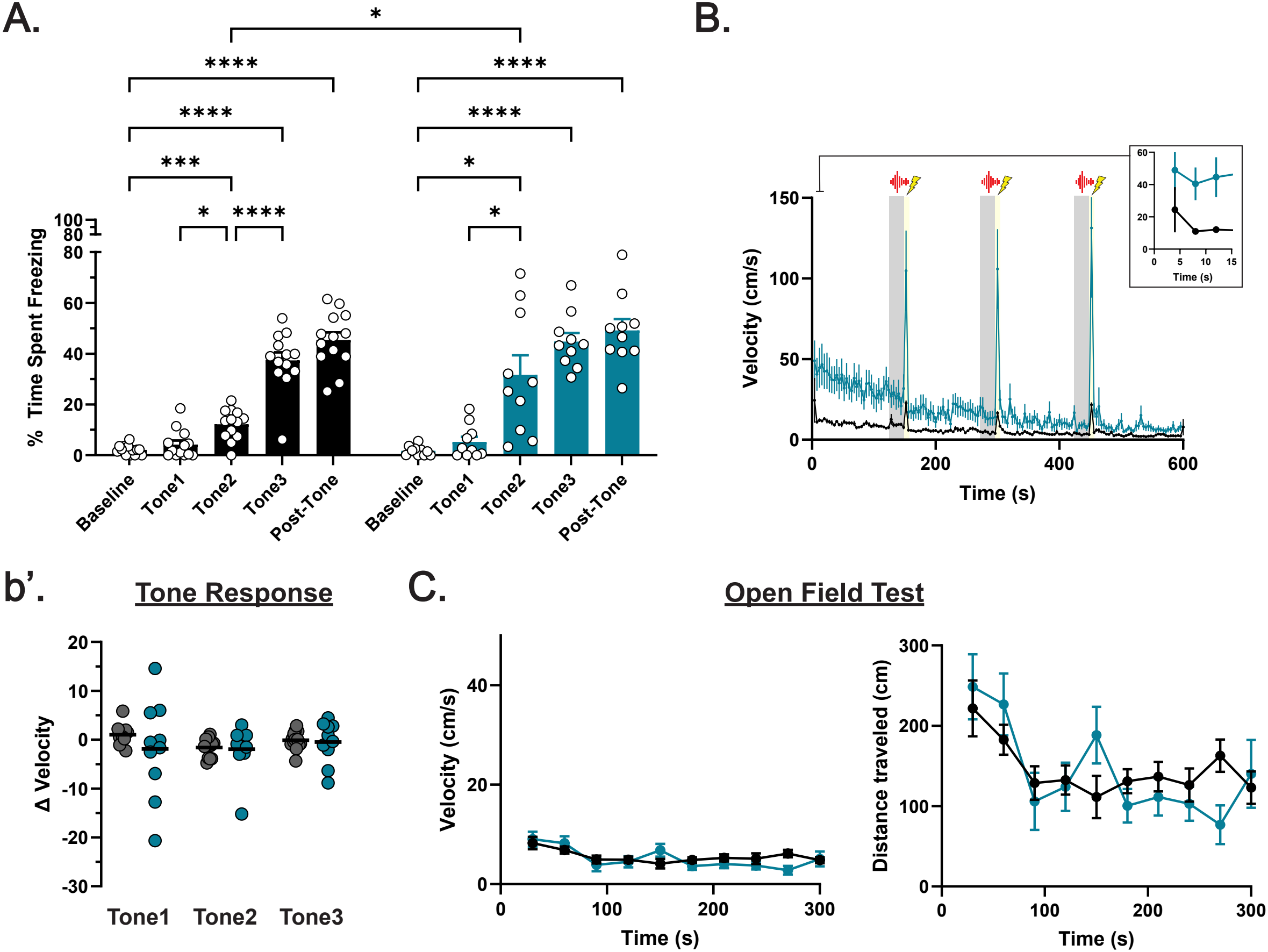
V_321_L mice exhibit an exaggerated locomotor response to acute inescapable threats. **A.** Bar graphs showing average percentage of time spent freezing during the training session of the cued-threat conditioning paradigm. Data are presented according to different epochs of the training session-baseline (BL; prior to Tone 1), tone presentations (Tones 1, 2, and 3), and post-tone period (period after the last tone-shock pairing until the end of the session). Every data point represents an individual animal and error bars represent SEMs. WT mice (N=13, black) and V_321_L mice (N=10, teal) show different patterns of freezing responses during the training session. Two-way RM ANOVA Genotype x Epoch p=0.0078, F(2.754, 57.84)=4.532; Epoch p<0.0001, F(2.754, 57.84)=121.3; Genotype p=0.0579, F(1, 21)=4.025. Both genotypes showed increased freezing relative to baseline during Tone 2, with V_321_L mice exhibiting greater freezing than WT controls. Freezing increased further between Tones 2 and 3 in WT mice, whereas no significant additional increase was detected in V_321_L mice. Bonferroni-corrected multiple comparisons: WT: BL vs. Tone 2 p=0.0005 (***), BL vs. Tone 3 p<0.0001 (****), BL vs. Post-tone p<0.0001 (****), Tone 1 vs. Tone 2 p=0.0115 (*), Tone 2 vs. Tone 3 p<0.0001 (****); V_321_L: BL vs. Tone 2 p=0.0297 (*), BL vs. Tone 3 p<0.0001 (****), BL vs. Post-tone p<0.0001 (****), Tone 1 vs. Tone 2 p=0.0226 (*), Tone 2 vs. Tone 3 p=0.4299. WT vs. V_321_L during Tone 2 p=0.0326 (*). All other multiple comparisons can be found in the statistical reporting table. **B.** Time course showing velocity of movement during the training session conducted in the dark. Each data point represents average velocity in a 4s time bin and error bars represent SEMs. V_321_L (teal) mice show significantly elevated velocity compared to WT mice (black) during shocks. Grey bars with red symbols represent the 30s tone (conditioned stimulus) which co-terminated with a mild footshock represented by the yellow lightning bolt symbols. Two-way RM ANOVA: Genotype x Time p=0.0003 (***) F (3.126, 65.65) = 7.112, Genotype p=0.0032 F (1, 21) = 11.04, Time p<0.0001 F (3.126, 65.65) = 15.31. Inset shows velocity of movement during the first 15 seconds after being transferred from the cage to the testing chamber during which WT mice show a rapid decline in velocity whereas V_321_L respond with a slower decline in velocity. (**b’**) There were no significant differences in changes in velocity from the pre-tone to tone period (ΔVelocity) between WT and V_321_L mice. ΔVelocity was calculated as the difference between the first 28s of each tone (before shock onset) and the 28s preceding the respective tone onset. Two-way RM ANOVA: Genotype x Tone p=0.5313 F (1.323, 27.79) = 0.5101, Genotype p=0.2645 F (1, 21) = 1.314. **C.** Velocity of movement during an open field test under bright light conditions. Each data point represents average velocity in a 30s time bin. There were no differences between WT (black) and V_321_L (teal) mice (N=4-5 mice per genotype). (Two-way RM ANOVA Genotype: p=0.6807 F (1, 7) = 0.1842). (**Left**) Time course showing velocity of movement during the OFT session conducted with a bright overhead light. Each data point represents average velocity in a 30s time bin and error bars represent SEMs. (**Right**) Time course showing distance traveled during the OFT session conducted with a bright overhead light. Each data point represents total distance traveled in a 30s time bin and error bars represent SEMs.

**Supplementary Figure 2.**
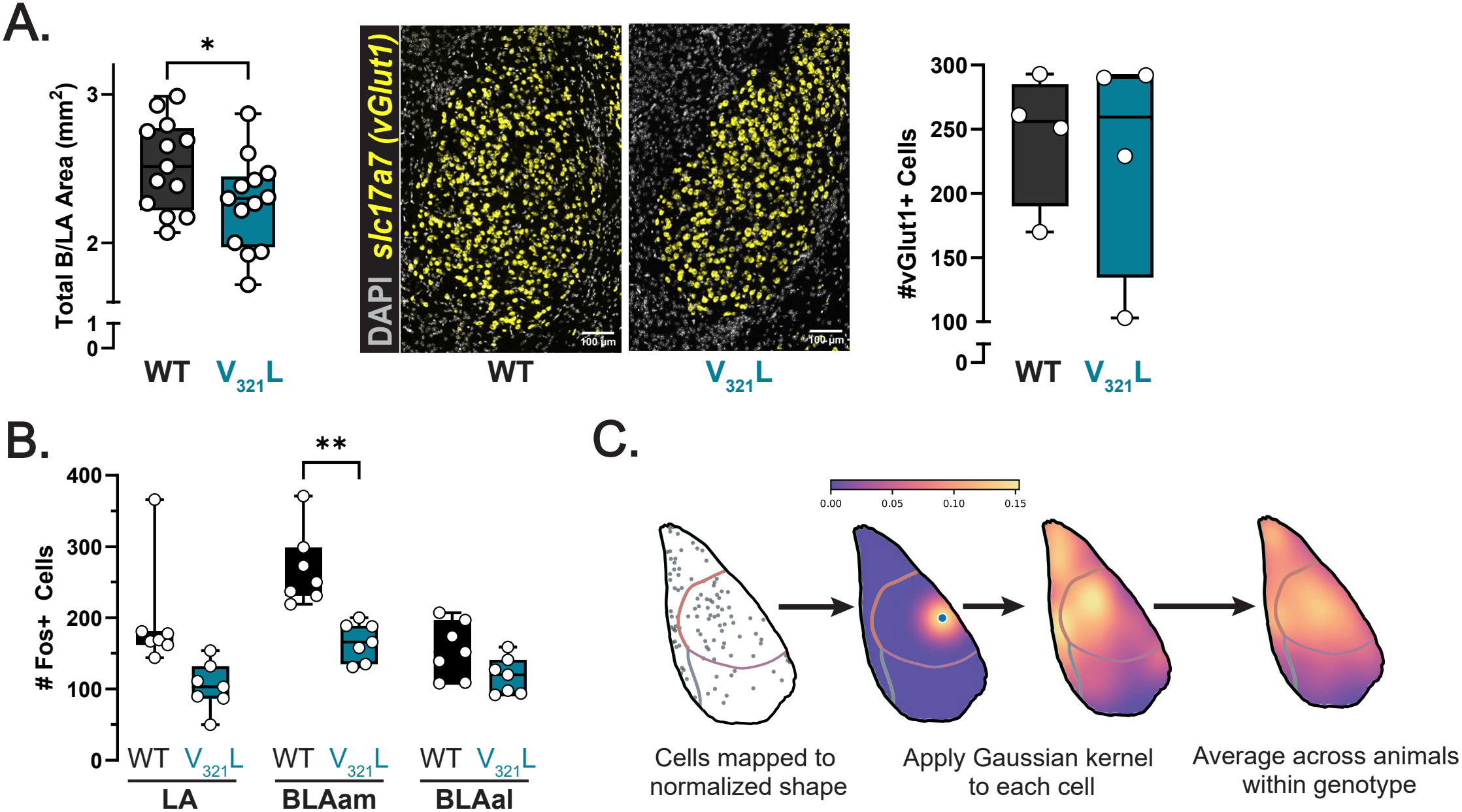
Numbers of vGlut1+ neurons are unaltered in V_321_L mice despite a smaller total B/LA area. **A.** (**Left**) Quantification of the total area encapsulated by the external and amygdalar capsules representing the B/LA. Each data point represents the total area of all B/LA across bregma locations from one animal (N=13 mice per genotype). There was a modest but statistically significant reduction in the total B/LA area between WT mice and V_321_L mice. Two-tailed Unpaired Welch’s t-test p=0.041 (*) t=2.160, df=23.98. (**Middle**) Representative images of WT and V_321_L B/LA at bregma -1.22 showing RNA FISH for slc17a7/vGlut1 (yellow). (**Right**) Quantification of vGlut1+ cell numbers in the B/LA of WT and V_321_L mice (N=4 sections from 3 mice/genotype). Two-tailed paired t-test p=0.6367 t=0.5237, df=3. **B.** Quantification of Fos+ cell numbers in B/LA subregions. V_321_L mice show a reduction in Fos+ cell numbers in LA and BLAam relative to WT mice. (Two-way RM ANOVA Genotype x Region p=0.0169(*) F (1.287, 15.45) = 6.432; Region p<0.0001(****) F (1.287, 15.45) = 39.24; Genotype p=0.0043(**) F (1, 12) = 12.33. Bonferroni corrected multiple comparisons: LA: WT vs. V_321_L p=0.0564; BLAam: WT vs. V_321_L p=0.0042(**); BLAal: WT vs. V_321_L p=0.1895) N=7 mice/genotype. **C.** Schematic of the analysis pipeline for data presented in Figure 2C (See methods for details). Briefly, Fos+ cells were mapped onto a median normalized B/LA shape for each bregma location. A Gaussian kernel was applied to each cell to generate a positional probability distribution. This process was iterated for each cell, and the resulting KDE density map was averaged across animals at each bregma location within genotype.

**Supplementary Figure 3.**
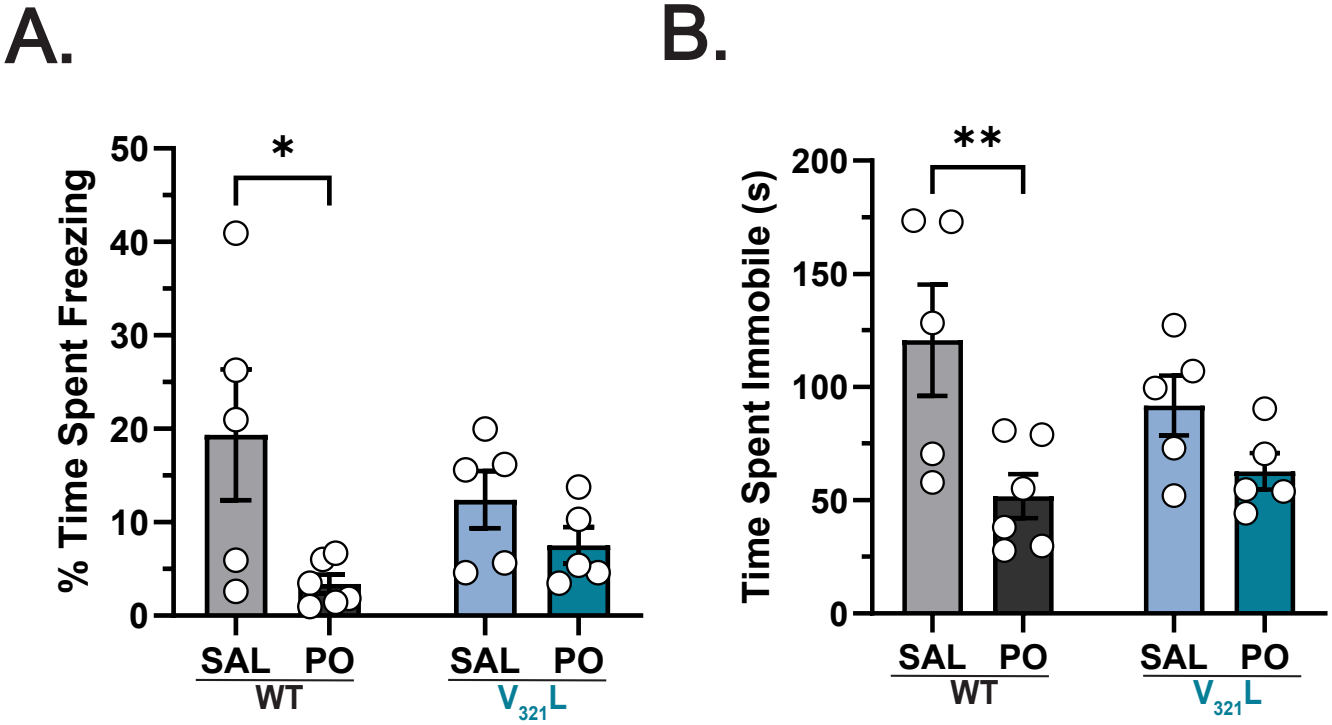
Freezing and immobility during saline and predator-odor exposure. **A.** Percentage of time spent freezing during the 5 min exposure session. WT mice showed decreased freezing in response to predator odor compared with saline, whereas no significant condition-dependent difference was detected in V_321_L mice (Two-way ANOVA Condition p=0.0136 F (1, 17) = 7.568. Bonferroni-corrected multiple comparisons, SAL vs. PO: WT p=0.0147 (*); V_321_L p=0.7678). **B.** Total time spent immobile during the exposure session. WT mice spent less time immobile in response to predator odor compared with saline, whereas no significant condition-dependent difference was detected in V_321_L mice (Two-way ANOVA Condition p=0.0044 F (1, 17) = 10.80. Bonferroni-corrected multiple comparisons, SAL vs. PO: WT p=0.0077 (**); V_321_L p=0.3895). WT-SAL (grey), WT-PO (black), V_321_L-SAL (periwinkle), and V_321_L-PO (teal). Each data point represents one animal. Bars represent means and error bars represent SEMs. N=5–6 mice per genotype per condition.

**Supplementary Figure 4.**
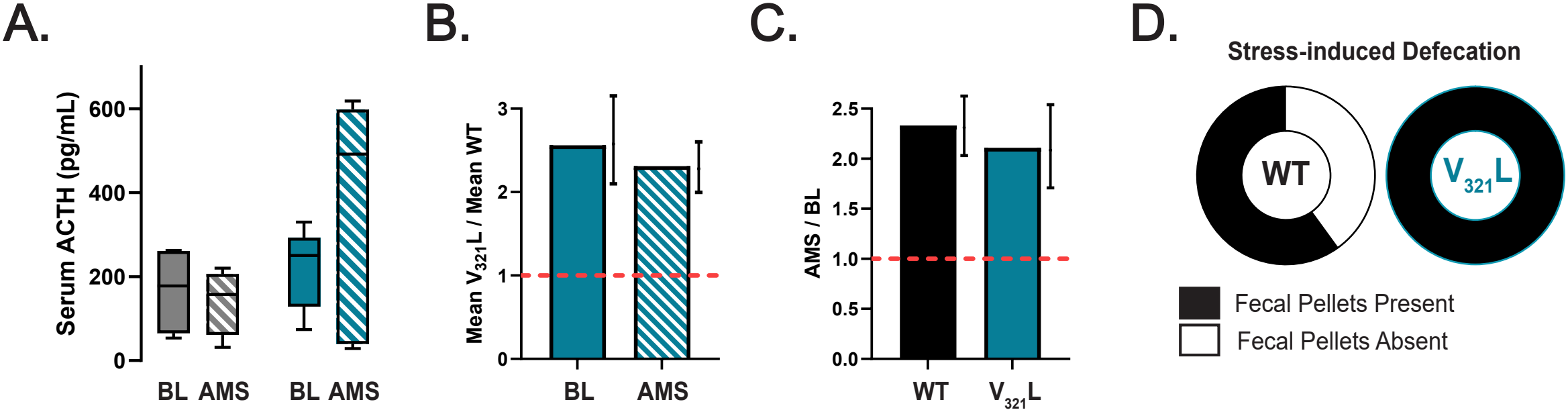
V_321_L mice are hyperresponsive to mild stress. **A.** Serum ACTH measurements from WT (dark grey) and V_321_L (teal) mice at baseline (BL) (solid fill) and after the acute mild stress (AMS) paradigm (striped) are displayed as box and whisker plots. Lines within the boxes represent the median and whiskers represent the range of the dataset. V_321_L mice show higher numerical serum ACTH responses but these do not meet the criteria for statistical significance. WT-BL (N=4 mice), WT-AMS (N=4 mice), V_321_L-BL (N=5 mice), and V_321_L-AMS (N=5 mice). **B.** Bar graphs show geometric means of corticosterone measurements in V_321_L mice at BL and after AMS normalized to geometric means of the respective WT groups. Error bars represent 95% confidence interval from “leave one out” analyses. Red dashed line indicates a fold-change of 1. **C.** WT and V_321_L mice both show an elevated corticosterone response in response to AMS. Bars represent fold-change between the geometric means of BL and AMS corticosterone measurements in WT and V_321_L mice. Dashed red line represents fold change of 1. Error bars represent 95% confidence intervals from “leave-one-out” analysis computing fold changes between conditions by iteratively leaving one animal out. **D**. V_321_L mice show elevated stress-induced defecation during the AMS paradigm. Fecal pellets were measured in the open field arena following the 5min test.

## References

1. Cooper, S.E., et al., A meta-analysis of conditioned fear generalization in anxiety-related disorders. Neuropsychopharmacology, 2022. 47(9): p. 1652–1661.

2. Kapur, S., Psychosis as a state of aberrant salience: a framework linking biology, phenomenology, and pharmacology in schizophrenia. Am J Psychiatry, 2003. 160(1): p. 13–23.

3. Pugliese, V., et al., Aberrant salience correlates with psychotic dimensions in outpatients with schizophrenia spectrum disorders. Ann Gen Psychiatry, 2022. 21(1): p. 25.

4. Robinson, T.E. and K.C. Berridge, The Incentive-Sensitization Theory of Addiction 30 Years On. Annu Rev Psychol, 2025. 76(1): p. 29–58.

5. Roiser, J.P., et al., Do patients with schizophrenia exhibit aberrant salience? Psychol Med, 2009. 39(2): p. 199–209.

6. Reininghaus, U., et al., Stress Sensitivity, Aberrant Salience, and Threat Anticipation in Early Psychosis: An Experience Sampling Study. Schizophr Bull, 2016. 42(3): p. 712–22.

7. Pool, E., et al., Stress increases cue-triggered “wanting” for sweet reward in humans. J Exp Psychol Anim Learn Cogn, 2015. 41(2): p. 128–36.

8. Tan, Z., et al., Dynamic ErbB4 Activity in Hippocampal-Prefrontal Synchrony and Top-Down Attention in Rodents. Neuron, 2018. 98(2): p. 380–393 e4.

9. Chohan, T.W., et al., Partial genetic deletion of neuregulin 1 modulates the effects of stress on sensorimotor gating, dendritic morphology, and HPA axis activity in adolescent mice. Schizophr Bull, 2014. 40(6): p. 1272–84.

10. Bi, L.L., et al., Amygdala NRG1-ErbB4 is critical for the modulation of anxiety-like behaviors. Neuropsychopharmacology, 2015. 40(4): p. 974–86.

11. Mei, L. and K.A. Nave, Neuregulin-ERBB signaling in the nervous system and neuropsychiatric diseases. Neuron, 2014. 83(1): p. 27–49.

12. Walss-Bass, C., et al., A novel missense mutation in the transmembrane domain of neuregulin 1 is associated with schizophrenia. Biol Psychiatry, 2006. 60(6): p. 548–53.

13. Bao, J., et al., Back signaling by the Nrg-1 intracellular domain. J Cell Biol, 2003. 161(6): p. 1133–41.

14. Chen, Y., et al., Intramembranous valine linked to schizophrenia is required for neuregulin 1 regulation of the morphological development of cortical neurons. J Neurosci, 2010. 30(27): p. 9199–208.

15. Rajebhosale, P., et al., Neuregulin1 Nuclear Signaling Influences Adult Neurogenesis and Regulates a Schizophrenia Susceptibility Gene Network within the Mouse Dentate Gyrus. J Neurosci, 2024. 44(43).

16. Rajebhosale, P., et al., Functionally refined encoding of threat memory by distinct populations of basal forebrain cholinergic projection neurons. Elife, 2024. 13.

17. Schindelin, J., et al., Fiji: an open-source platform for biological-image analysis. Nat Methods, 2012. 9(7): p. 676–82.

18. Hintiryan, H., et al., Connectivity characterization of the mouse basolateral amygdalar complex. Nat Commun, 2021. 12(1): p. 2859.

19. Le Minh, N., et al., Glucocorticoid hormones inhibit food-induced phase-shifting of peripheral circadian oscillators. EMBO J, 2001. 20(24): p. 7128–36.

20. Benjamini, Y. and Y. Hochberg, Controlling the False Discovery Rate: A Practical and Powerful Approach to Multiple Testing. Journal of the Royal Statistical Society: Series B (Methodological), 1995. 57(1): p. 289–300.

21. Nuzzo, R., Scientific method: statistical errors. Nature, 2014. 506(7487): p. 150–2.

22. Grubbs, F.E., Procedures for Detecting Outlying Observations in Samples. Technometrics, 1969. 11(1): p. 1–21.

23. Janak, P.H. and K.M. Tye, From circuits to behaviour in the amygdala. Nature, 2015. 517(7534): p. 284–92.

24. Terburg, D., et al., The Basolateral Amygdala Is Essential for Rapid Escape: A Human and Rodent Study. Cell, 2018. 175(3): p. 723–735 e16.

25. Hajos, N., Interneuron Types and Their Circuits in the Basolateral Amygdala. Front Neural Circuits, 2021. 15: p. 687257.

26. Izumi, T., et al., Retrieval of conditioned fear activates the basolateral and intercalated nucleus of amygdala. J Neurosci Res, 2011. 89(5): p. 773–90.

27. Hammack, R.J., et al., Anterior basolateral amygdala neurons comprise a remote fear memory engram. Front Neural Circuits, 2023. 17: p. 1167825.

28. Kim, J., et al., Antagonistic negative and positive neurons of the basolateral amygdala. Nat Neurosci, 2016. 19(12): p. 1636–1646.

29. Beyeler, A., et al., Organization of Valence-Encoding and Projection-Defined Neurons in the Basolateral Amygdala. Cell Rep, 2018. 22(4): p. 905–918.

30. De Boer, S.F. and J.M. Koolhaas, Defensive burying in rodents: ethology, neurobiology and psychopharmacology. Eur J Pharmacol, 2003. 463(1-3): p. 145–61.

31. Lesuis, S.L., et al., Stress disrupts engram ensembles in lateral amygdala to generalize threat memory in mice. Cell, 2025. 188(1): p. 121–140 e20.

32. Monnikes, H., B.G. Schmidt, and Y. Tache, Psychological stress-induced accelerated colonic transit in rats involves hypothalamic corticotropin-releasing factor. Gastroenterology, 1993. 104(3): p. 716–23.

33. Sahay, A., et al., Increasing adult hippocampal neurogenesis is sufficient to improve pattern separation. Nature, 2011. 472(7344): p. 466–70.

34. Corder, G., et al., An amygdalar neural ensemble that encodes the unpleasantness of pain. Science, 2019. 363(6424): p. 276–281.

35. Lu, Y., et al., Maintenance of GABAergic activity by neuregulin 1-ErbB4 in amygdala for fear memory. Neuron, 2014. 84(4): p. 835–46.

36. Wu, K., et al., Distinct circuits in anterior cingulate cortex encode safety assessment and mediate flexibility of fear reactions. Neuron, 2023. 111(22): p. 3650–3667 e6.

37. Corlett, P.R. and K.M. Fraser, 20 Years of Aberrant Salience in Psychosis: What Have We Learned? Am J Psychiatry, 2025. 182(9): p. 819–829.

